# Quantitative phase imaging beyond 1 mm in bulk tissue with near-infrared scanning-qOBM and optical clearing

**DOI:** 10.64898/2026.12.05.771620

**Authors:** Kehui Zhao, Zhenmin Li, Srinidhi Bharadwaj, Jacob P. Callaway, Guosong Hong, Francisco E. Robles

## Abstract

Quantitative oblique back-illumination microscopy (qOBM) enables 3D quantitative phase imaging (QPI) and refractive index tomography of opaque biological specimens; however, the penetration depth of this technology has been limited. In this work, we address this limitation using scanning qOBM (S-qOBM), a variant that integrates a conventional laser scanning microscope (LSM) system operating in the near-infrared (NIR) with a temporally reversed qOBM configuration. With this configuration, we investigate the first and second NIR optical windows, spanning wavelengths from 850 nm to 1300 nm, for tissue imaging. Variations in imaging depth across different wavelengths show strong agreement with theoretical and empirically-assessed effective attenuation lengths (EALs). Results demonstrate that S-qOBM achieves a penetration depth of *∼*1.5-2 EALs, which results in a maximum imaging depth of ***>***500 ***µ*m** using 1300 nm illumination. To further reduce scattering and increase imaging penetration depth, we use fluorescein–an FDA-approved dye–as an optical clearing agent (OCA). With the OCA, subcellular contrast is observed at an imaging depth of up to *∼*1.5 mm. Larger histological structures can also be observed beyond 2 mm. This approach can be easily incorporated into any LSM system as well as a wide-field imaging configuration with an NIR sensitive camera, and the clearing protocols can potentially be applied in-vivo. Given its simplicity and clear subcellular contrast, we expect this approach to have wide-ranging implications for basic biomedical research as well as future clinical applications.

## 1 Introduction

Quantitative phase imaging (QPI) is widely used for label-free imaging of cells and thin tissues because it provides rich, noninvasive, quantitative subcellular contrast based on spatial variations in the real part of the complex refractive index (RI), *n*^*′*^ [1, 2]. However, the intrinsic transmission-based configuration of QPI limits its application to thin samples, with a thickness of a single cell or a few cells. To overcome this significant limitation, we recently developed a simple and robust technique called quantitative oblique back-illumination microscopy (qOBM), which provides the same subcellular quantitative detail and nanometer-scale sensitivity as QPI and RI tomography, but now using an epi-illumination configuration that enables tomographic (3D) imaging of arbitrarily thick samples [3, 4]. qOBM leverages oblique illumination through multiply-scattered light in thick tissues to enable cross sectional differential phase contrast [5]. By quantifying the physical properties of the microscope and estimating [3, 4] or measuring [6] the angular distribution of light at the focal plane within the thick sample, qOBM produces quantitative RI information, which yields important insight into the biophysical properties of intact bulk tissues. Different from back-scattering-based technologies, such as optical coherence tomography (OCT) [7] and reflectance confocal microscopy (RCM) [8], qOBM measures the forward scatter field which yields improved sensitivity to low-frequency structures of the sample, a critical feature for characterizing histologically–relevant subcellular and cellular structures [3–5, 9]. Thus, qOBM is well suited to address a number of biomedical and clinical challenges [10–13].

Despite the advantages of qOBM, the penetration depth of this technology remains limited. To date, qOBM systems have been designed to operate within the visible to sub-850 nm spectral window [3, 6, 11, 12, 14], resulting in limited imaging depth due to pronounced photon scattering in biological tissue in this spectral range [15]. Indeed, multiphoton microscopy (MPM) benefits significantly from switching to longer wavelengths such as 1300 nm and 1700 nm, as scattering is reduced, allowing the excitation light to reach deeper depths [16]. However, in qOBM, image contrast is derived from RI changes, which is also what leads to scattering, thus it remains unclear if moving to longer wavelengths can improve penetration depth. On the one hand, scattering is lower using longer wavelengths, which should increase imaging depth; on the other hand, lower scattering means less RI contrast, which should reduce the signal for qOBM and hence reduce the penetration depth. A recent study applied long-wavelength (1650 nm) OBM and showed that some structures could be observed at significantly deeper depths than can be observed using shorter wavelengths [17]. However, that implementation exhibited diminished qualitative differential phase contrast, little to no cellular or subcellular contrast (particularly at depth), and did not provide a basis for understanding the limitations of phase contrast-imaging-depth. Thus, it remains unclear whether imaging with longer wavelengths under reduced scattering conditions (and hence lower RI contrast) enables deep tissue imaging with cellular and subcellular contrast and to what extent.

In this work, we continue exploring this dichotomy and show that the penetration depth of qOBM can indeed be significantly improved using longer wavelengths without sacrificing contrast and subcellular detail. We develop a scanning qOBM (S-qOBM) system that enables facile exploration of the penetration depth’s spectral dependence from 850 nm to 1300 nm. Experimental results show a relatively constant dependence between the effective attenuation length (EAL) of light and the penetration depth of qOBM. Based on these findings, which show minimal loss of image contrast with reduced scattering (i.e., RI variations), we further show that in-vivo-compatible optical clearing significantly enhances the penetration depth of qOBM without significantly sacrificing contrast and subcellular detail. We demonstrate clear cellular and subcellular contrast up to *∼* 1.5 mm in tissue, with larger histological structures visible beyond *∼* 2 mm. This work also outlines how the imaging depth could be further improved, offering unprecedented capabilities for many biomedical and clinical applications.

## 2 Results

### 2.1 Scanning (S)-qOBM

Based on time reversal symmetry, the conventional qOBM geometry—comprising oblique back-illumination and wide-field detection [3–5]—can be temporally inverted to a point scanning system with diffuse light collection [18]. This motivated the construction of a time-reversed qOBM system using an LSM platform that enables rapid spectral tuning (Fig. 1**a**). The system is driven by a tunable femtosecond (fs) laser (Insight X3+, Spectra Physics) operating within the spectral range of 850–1300 nm. To mitigate potential nonlinear photodamage, all pulses pass through a pulse-stretcher window that temporally broadens them from 100 to 700 fs before entering the scanning system. Notably, a lower-cost continuous wave (CW) laser would be sufficient for S-qOBM. Light is focused within thick tissue and, similar to qOBM, the photons undergo thousands of scattering events, which eventually exit the tissue surface, and are collected by four optical fibers. The fibers are arranged 90 degrees apart, and each pair is positioned diametrically opposite (Fig. 1**b**). Each fiber is coupled to a photodetector (PD), generating four images simultaneously (Fig. 1**c**) that serve as the raw captures for qOBM reconstruction [19].

**Fig. 1.**
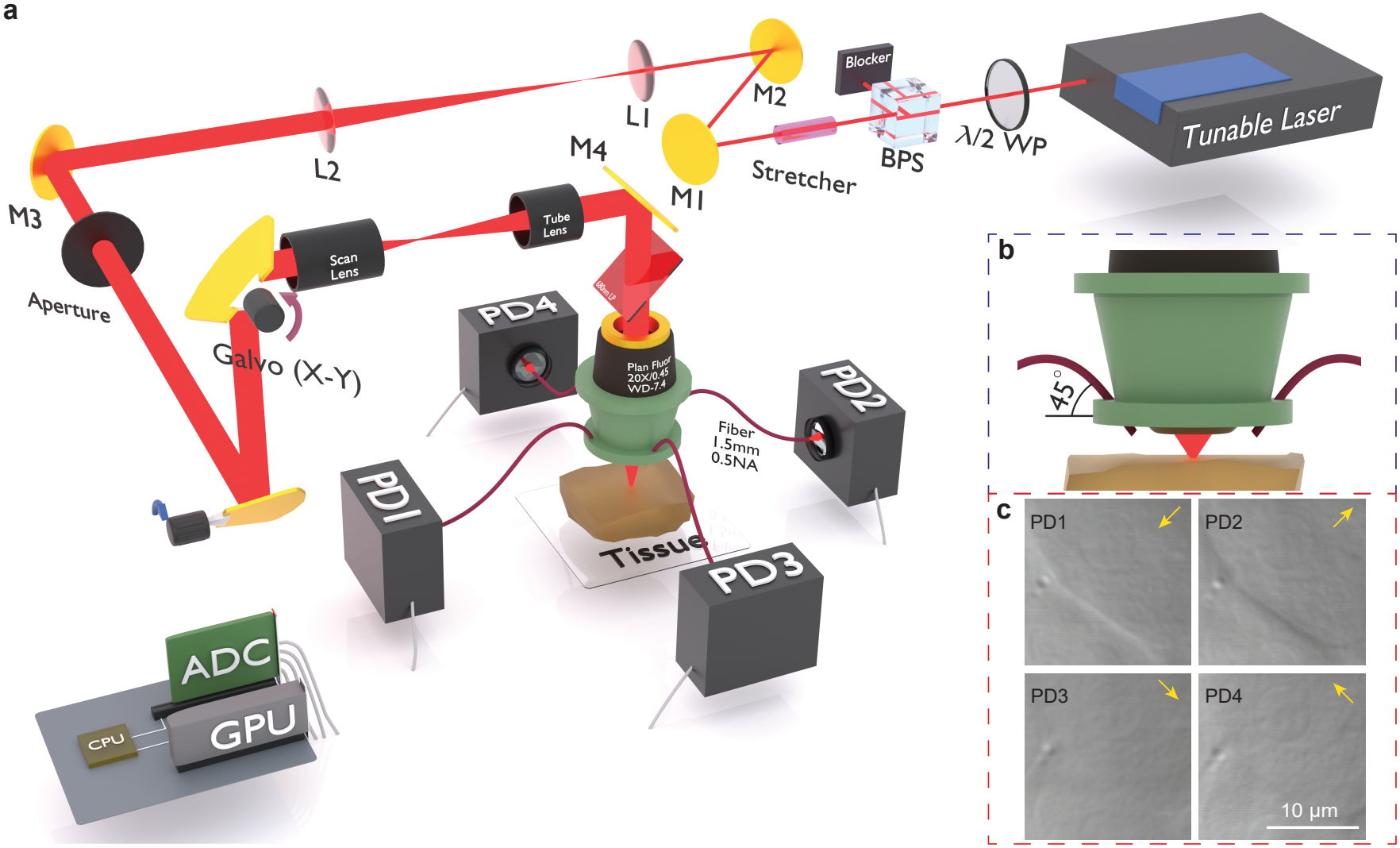
S-qOBM system. **a**, Schematic of the S-qOBM system built around a commercialized multiphoton scanning platform. **b**, Side view showing each fiber positioned at a 45 degree angle relative to the horizontal line. **c**, Four raw images acquired from four detectors. Due to the unique geometry, images contain distinct phase information. Each single capture has a field of view (FOV) of 532 *µ*m *×* 532 *µ*m. An 18 *µ*m × 18 *µ*m region of interest (ROI) is shown here.

Reconstruction of qOBM images from the raw captures of each fiber follows an identical procedure to that of wide-field qOBM [3, 4], which we briefly outline in the Methods Section. Figure 2**a** shows a wide-field qOBM phase image of ex-vivo mouse liver with 850 nm illumination, while Fig. 2**b** and 2**c** show (time-reversed) S-qOBM images of the same tissue acquired at 850 and 1300 nm, respectively. All images were acquired at a shallow depth (a few microns into the tissue) using the same 20*×*, 0.45 NA objective. Despite clear differences in hardware, the wide-field (conventional) and scanning (time-reverse) qOBM systems show nearly identical structures, which clearly demonstrates the equivalence of qOBM and S-qOBM. Specifically, cellular and subcellular structures, including high refractive index lipid puncta and cell nuclei, are readily identifiable in all three images. We do note that the 1300 nm S-qOBM exhibits slightly reduced resolution due to the longer wavelength, as expected. The lateral and axial resolutions of S-qOBM at 1300 nm are 1.48 *µ*m and 11.29 *µ*m, respectively (Supplementary Fig. S2).

**Fig. 2.**
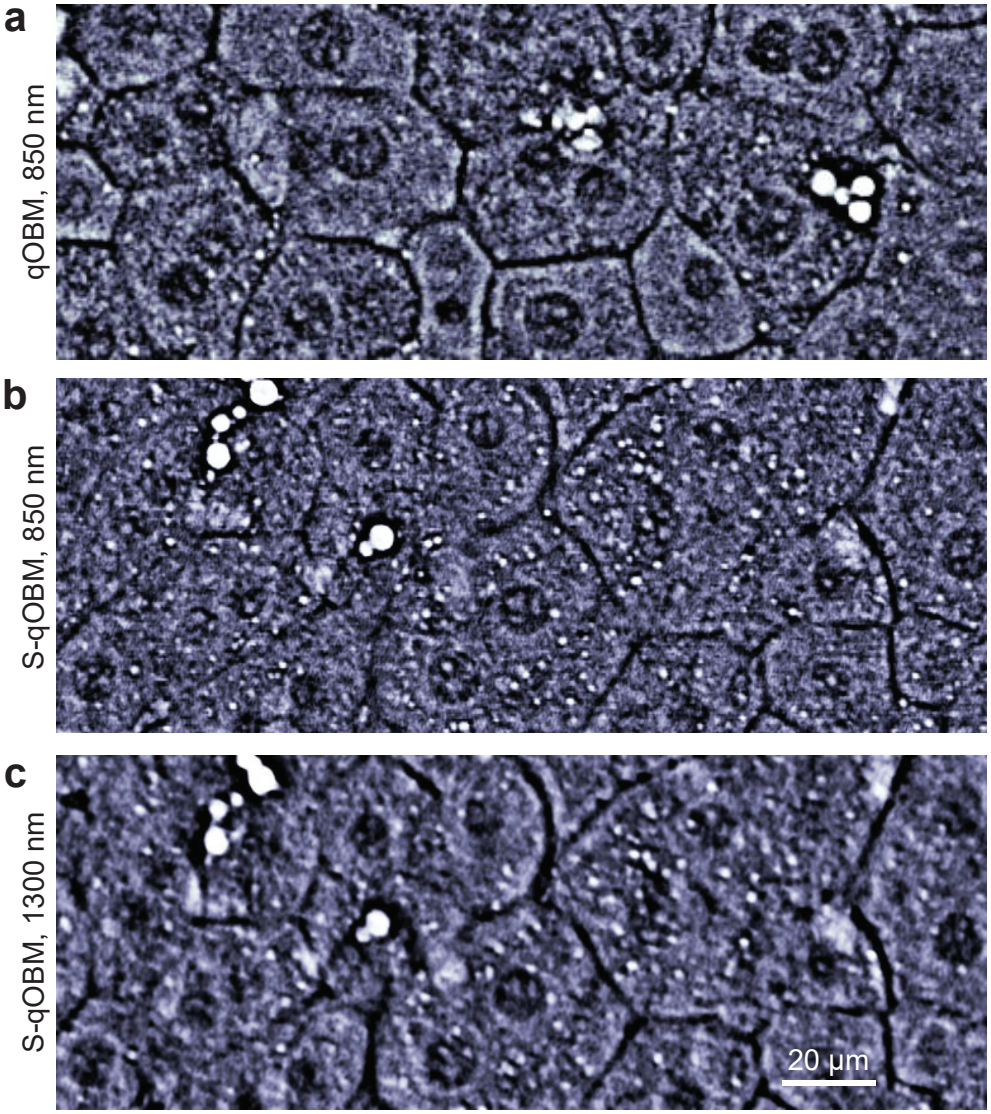
Comparison of ex-vivo mouse liver images from different qOBM imaging configurations. **a**, Wide-field qOBM configuration with 850 nm illumination. **b**, S-qOBM configuration with 850 nm illumination and **c**, 1300 nm illumination. Cropped from a 532 *µ*m *×* 532 *µ*m FOV.

### 2.2 Wavelength-dependent imaging depth of S-qOBM

In this section, ex-vivo images of mouse brain and liver were acquired immediately following dissection. The dwell time of the pixels was set to 2 *µ*s and the images were acquired with a resolution of 1024 *×* 1024 pixels per frame. The FOVs of 532 *µ*m *×* 532 *µ*m and 203 *µ*m *×* 203 *µ*m were obtained using the 20*×* and 60*×* objectives, respectively. The resulting acquisition rate under these imaging conditions was 0.2 (frames per second) fps. The z-axis scanning path was kept identical across all wavelengths. At each imaging depth, three frames were averaged. Detailed descriptions of the scanning configuration and acquisition settings are provided in the Methods section.

To begin, a power-dependent experiment was conducted to determine the optimal illumination power for subsequent imaging sessions. With all other parameters (gain, dwell time, and DC offset) kept constant, varying levels of power were delivered to the sample surface to verify the effect on imaging performance. As shown in Supplementary Fig. S3, imaging with a 20*×* objective using 1300 nm light only requires a few (2-3) milliwatts of power. Below this threshold, reduced power leads to shallower imaging depths due to lower signal-to-noise ratio (SNR). Above this value, further improvements in SNR are less noticeable and, more critically, no additional meaningful improvements in penetration depth are observed with increasing power, meaning the depth is not ultimately limited by the number of photons launched into the tissue. When imaging with 850 nm light using a 60*×* objective, the improvements in image quality become less pronounced once the power reaches 10–15 mW (see Fig. S4) . This is quantified in Fig. S4 using image entropy, peak signal-to-noise ratio (PSNR), and structural similarity index measure (SSIM). A similar trend was observed when imaging with a 60*×* objective and 1300 nm light, where we found that 3–4 mW is optimal. By comparing the minimum power required for this experiment to the responsivity spectrum of the photodetector (PDA20CS2, Thorlabs), we conclude that to achieve the maximum imaging depth at a given wavelength, the power needed is inversely proportional to the responsivity, which is expected (Supplementary Fig. S4, Panel **g**). This also serves as a guide for the following wavelength-dependent S-qOBM imaging experiments, where the illumination power was adjusted at different wavelengths so that the product of the responsivity and power remained constant (approximately 3 mA). For comparison, deep tissue imaging with MPM requires tens to hundreds times more power [20], plus substantial effort to optimize pulse width and repetition rate, which are critical for deep tissue imaging with MPM [21], but irrelevant for qOBM.

The image matrix in Fig. 3**a** demonstrates the profound impact of wavelength selection on imaging depth. Here, we used a mouse brain sample. Blood cells at a superficial depth of 7 *µ*m can be clearly observed at all illumination wavelengths. At *∼* 100 *µ*m, some loss of contrast can be seen with 850 nm illumination, while illumination with 900 nm and longer wavelengths yield images with contrast similar to that at shallower depths. Within the shallow depth range (*<*100 *µ*m), images acquired using 1300 nm may not be optimal compared to those captured using shorter wavelengths given the reduction in spatial resolution. However, at greater depths, the structural information captured with 1300 nm becomes substantially richer (i.e., better contrast) relative to the shorter wavelengths. This is not surprising, given that shorter wavelength photons, which encode finer structural information, are increasingly scattered and retain less information about the tissue’s (sub)cellular RI distribution with increasing depth. However, it is notable that the cellular and subcellular detail remains largely consistent even at 1300 nm where the endogenous RI contrast is inherently lower; for example, nuclei remain easily identifiable at 410 *µ*m with 1300 nm illumination. Remarkably, some cellular structures are still discernible at *∼* 510 *µ*m, demonstrating more than a twofold increase in imaging depth compared to 850 nm.

**Fig. 3.**
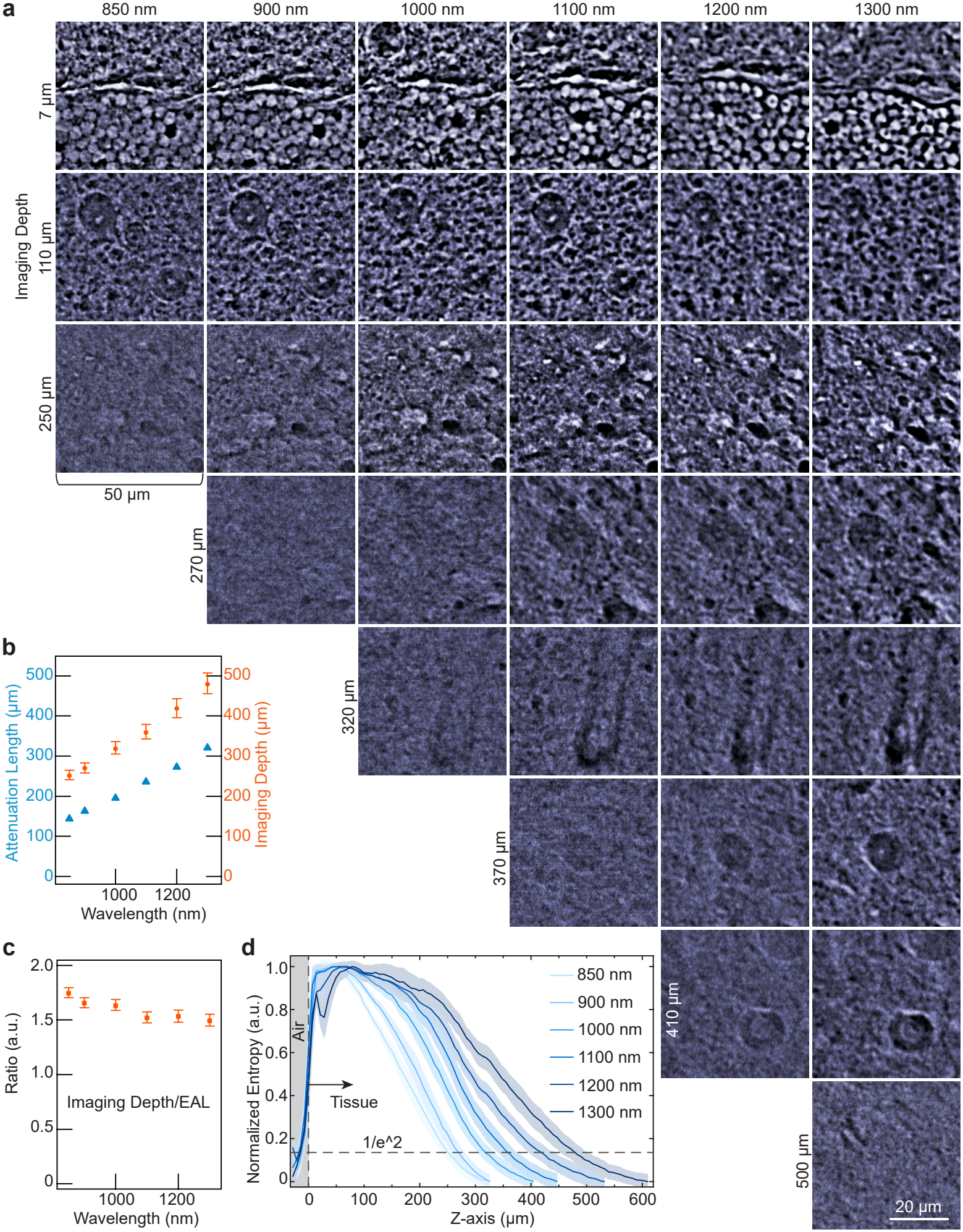
Wavelength-dependent penetration depth of S-qOBM in mouse brain tissue. **a**, Phase images from cross-sections of mouse brain acquired at various depths using different wavelengths of illumination with a 20× objective. A 50 *µ*m × 50 *µ*m tile was selected from a 532 *µ*m × 532 *µ*m FOV. **b**, EAL (blue triangles) calculated by numerically solving eq (1), and maximum imaging depth (orange circles) obtained at different wavelengths. **c**, Ratio of imaging-depth-to-EAL across wavelengths. **d**, Normalized entropy as a function of imaging depth. Solid curves and shaded regions represent the mean and *±*1 standard deviation across nine image tiles, respectively. Maximum imaging depths and their uncertainties were determined from the mean entropy and its *±*1 standard-deviation bounds at their 1*/e*^2^ thresholds.

To quantitatively evaluate the penetration depth of S-qOBM, we used entropy to measure the information content at each wavelength as a function of imaging depth. At each depth, entropy was calculated for nine equally sized tiles covering the 532 *µ*m *×* 532 *µ*m FOV, and the mean and standard deviation were determined across the nine tiles. The resulting entropy profile for each wavelength was then normalized to its own maximum value to compare the depth-dependent decay across wavelengths. Moreover, images acquired at different wavelengths were acquired from exactly the same regions, providing an ideal setup to evaluate the penetration depth’s spectral dependence. This highlights the importance of the S-qOBM system with a tunable laser for this evaluation.

The entropy profiles from different wavelengths showed a consistent trend: As the focal plane moved from air toward the tissue surface (from -40 to 0 *µ*m along the z-axis), the entropy value increased sharply, followed by a gradual decay (Fig. 3**d**). For clarity of visualization, the entropy data were smoothed using a 5-point box moving-average filter (this was done for all entropy plots unless explicitly stated otherwise– representative raw entropy data are provided in the Supplementary Fig. S17**a**). As expected, the 1300 nm illumination exhibited the slowest entropy decay due to its superior penetration capability. At each wavelength, the images corresponding to an entropy value of 1*/e*^2^ were plotted as the final image in each column of Fig. 3**a**. Beyond this depth, the information content in the images becomes indistinguishable from noise. We therefore define the imaging depth as the depth at which the entropy decreases to 1*/e*^2^ of its maximum value. The lower and upper uncertainty bounds of the imaging-depth were determined from the corresponding 1*/e*^2^ thresholds crossings of the lower and upper entropy values *±*1 standard deviation (SD) away from the mean. The imaging depth achieved with each wavelength is shown in Fig. 3**b** (orange circles). The figure also plots the effective attenuation length (EAL or *l*_*e*_), a parameter commonly used in MPM to characterize the theoretical limits of imaging depth [22, 23], defined as,

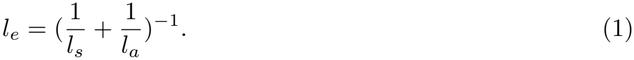

Here, *l*_*s*_ denotes the scattering mean free path, and *l*_*a*_ represents the absorption path length [24]. The scattering mean free path used in this work was calculated using a Mie theory–based tissue model, following established methods reported in previous studies [24–26] that show excellent agreement with experimental values [15, 24, 27–29]. Details of the model and the calculation procedures for *l*_*s*_ and *l*_*e*_ are provided in Supplementary Sections S5 and S6, respectively. (We use a theoretical model here because this will be modified in the section below to analyze optically cleared tissues.) Note that within the imaging windows used in this study, *l*_*e*_ is predominately governed by *l*_*s*_ [15]. The EAL values at different wavelengths range from *∼*110 *µ*m at 850 nm to *∼*320 *µ*m at 1300 nm and are shown in Fig. 3**b** (blue triangles). The imaging-depth-to-EAL ratio is plotted as a function of wavelength in Fig. 3**c** and remains relatively constant at 1.6 *±* 0.1. This result is consistent with our previous brain tissue studies, which reported similar penetration depths and corresponding imaging-depth-to-EAL ratios of approximately 1.5–2 [14, 30].

Similar experiments were also conducted on mouse liver (Supplementary Fig. S9), where a comparable trend was observed and the maximum imaging depth-to-EAL ratio reached approximately 1.9 *±* 0.1. Ratios exceeding 2 are also not uncommon in mouse liver tissue, as shown in Supplementary Fig. S18.

### 2.3 Optical Clearing

Motivated by the observation that reduced scattering at longer wavelengths yields greater penetration depth without an appreciable loss of image contrast, we next sought to further increase the penetration depth through optical clearing. Here, we used a recently developed clearing method based on strongly absorbing molecules to achieve optical transparency; importantly, the method is also compatible with living biological tissues in-situ [31, 32]. According to the principle of causality [33], the real and imaginary components, *n*^*′*^ and *κ*, of the complex RI, *ñ* = *n*^*′*^ + *iκ*, are intrinsically linked through the Kramers–Kronig (K–K) relations. A simplified derivation based on the Lorentz oscillator model is provided in Supplementary Section S8. Expressed in terms of wavelength, *λ* = 2*πc/ω*, where *ω* is the angular frequency, the K–K relation can be written as

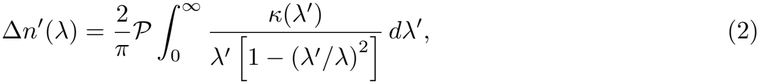

where *P* denotes the Cauchy principal value, *κ*(*λ*) denotes the imaginary component of the complex RI of fluorescein in this case, and Δ*n*^*′*^(*λ*) denotes the corresponding fluorescein-induced increment in the real RI [34]. The real RI of the final solution is therefore approximated as

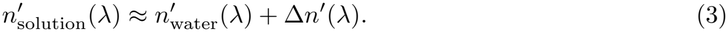

Additional details regarding the derivation and numerical implementation are provided in Supplementary Section S9. According to this relation, absorbers with a strong absorption peak, corresponding to a large *κ*, and a narrow absorption linewidth, Γ, can produce an increase in *n*^*′*^ on the long-wavelength side of the absorption band, thereby enabling refractive-index matching and reducing scattering.

In this work, we used fluorescein disodium, commonly referred to as fluorescein sodium and used in FDA-approved diagnostic formulations, as an experimental optical clearing agent (OCA). It features a pronounced absorption peak at *∼*495 nm and a linewidth Γ *∼*20 nm (gray dashed line in Fig. 4**d**), making it a suitable candidate for modulation of the RI. Compared to tartrazine [31, 32, 35], fluorescein offers multiple advantages: its absorption peak is red shifted (from *∼*430 nm for tartrazine to *∼*500 nm for fluorescein), yet remains well below the NIR imaging windows, resulting in minimal absorption-related loss [36]. Moreover, fluorescein has a long history of clinical use, whereas tartrazine lacks sufficient safety data regarding its topical use [37].

**Fig. 4.**
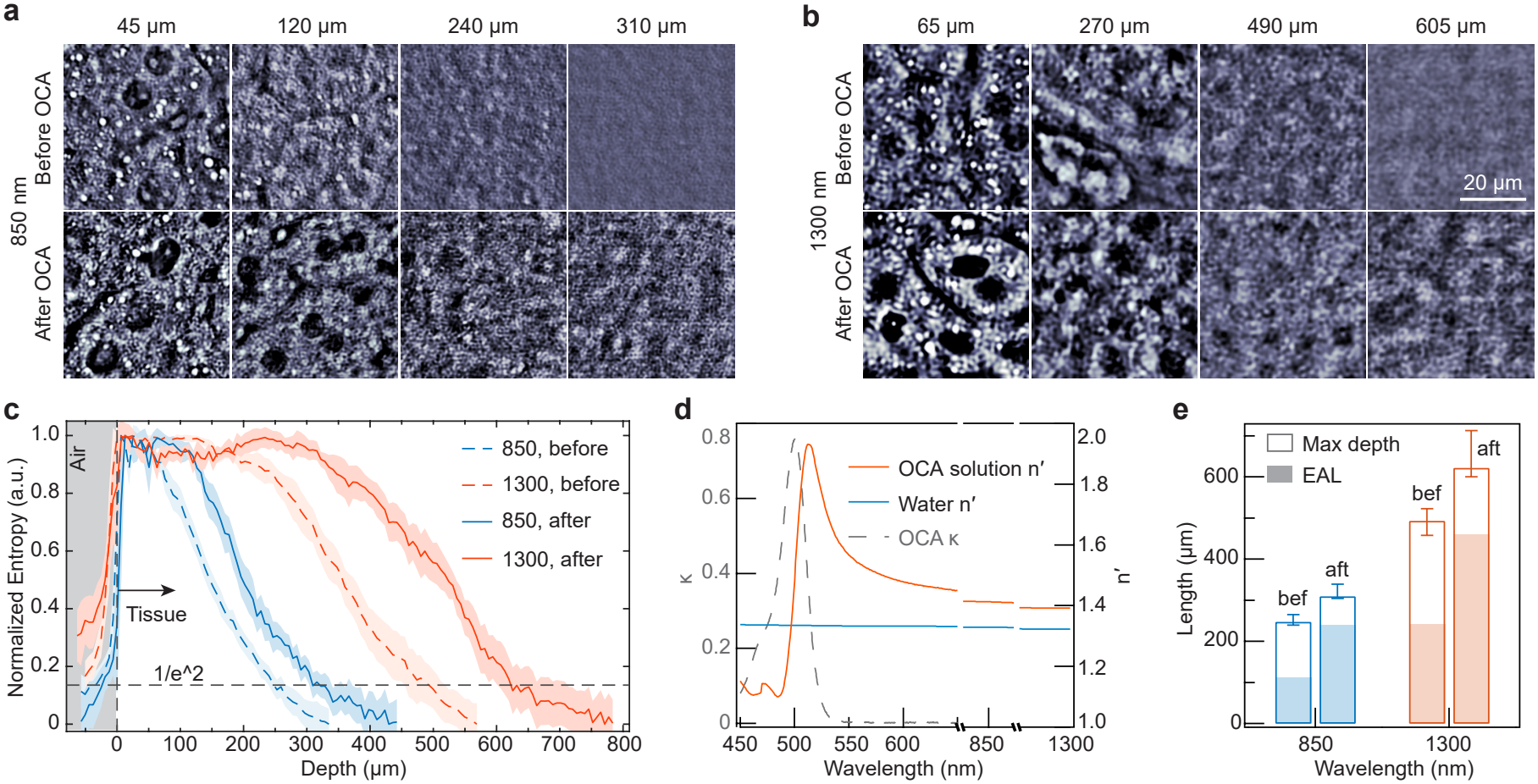
Fluorescein-assisted optical clearing enhances imaging depth in mouse liver. **a**,**b**, S-qOBM phase images of mouse liver acquired at different depths using 850 and 1300 nm illumination before and after 60 min of immersion in fluorescein disodium solution. Images acquired at 850 and 1300 nm were spatially matched for each condition. **c**, Entropy analysis of images acquired at each depth with different wavelengths. Dashed and solid curves indicate measurements before and after optical clearing, respectively, and shaded regions indicate ±1 SD across nine image tiles. **d**, RI of water, 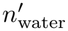(blue solid); imaginary RI component of the OCA, *κ* (gray dashed); and K–K-estimated real RI component of the OCA solution, 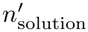 (orange solid) [38–40]. **e**, EAL (filled bars) and maximum imaging depth (open bars) before and after optical clearing at 850 and 1300 nm. Error bars for the maximum imaging depth were derived from the 1*/e*^2^ threshold crossings of the entropy SD bounds.

To evaluate the effectiveness of fluorescein as an OCA for S-qOBM in the NIR region, mouse liver tissue was soaked in a 0.94 M fluorescein disodium solution for 60 min. The same sample was imaged before and after OCA treatment, while all imaging settings remained unchanged. For this particular mouse liver sample, the maximum imaging depth prior to optical clearing was approximately 240 *µ*m with 850 nm illumination and 490 *µ*m with 1300 nm illumination (top row of Fig. 4**a**,**b**). Following optical clearing, improvements in imaging depth were observed while still enabling clear visualization of subcelluar structures such as nuclei and lipids. At 850 nm, the imaging depth increased to approximately 310 *µ*m, a *∼*30% improvement. At 1300 nm, the imaging depth increased to *∼*610 *µ*m, a 25% improvement (bottom row of Fig. 4**a**,**b**). The corresponding image entropy as a function of imaging depth is shown in Fig. 4**c**. The maximum imaging depth was determined as the depth at which the image entropy decayed to 1*/e*^2^ of its maximum value, consistent with the criterion described in Section 2.2.

The slightly greater relative improvement observed at 850 nm can be understood from the wavelength-dependent RI modification induced by fluorescein disodium. In Fig. 4**d**, the blue curve represents the RI of water [38], whereas the orange curve shows the K–K-estimated RI of the fluorescein disodium solution [39, 40]. Details of the numerical evaluation of Eq. (2) are provided in the Supplementary Section S9. For the 0.94 M fluorescein disodium solution, the refractive indices at 850 and 1300 nm were 1.41 and 1.39, respectively, compared with 1.33 and 1.32 for water at the corresponding wavelengths.

Using these wavelength-dependent RI values, we adapted the tissue-scattering model described above [24, 25] to estimate the scattering properties and EAL of optically cleared tissue (Supplementary Section S9). The calculation assumes complete replacement of the tissue aqueous content by the OCA and therefore represents the EAL expected under idealized, fully cleared conditions. The corresponding dependence of the scattering mean free path, *l*_*s*_, with RI tuning is shown in Supplementary Fig. S13. At the estimated RI increases of Δ*n* = 0.084 at 850 nm and Δ*n* = 0.069 at 1300 nm, *l*_*s*_ increases to approximately 2.1 and 1.9 times its value in water *l*_*s*,0_, respectively. Although the 1300 nm curve shows a larger increase in *l*_*s*_*/l*_*s*,0_ for the same Δ*n*, but under the experimental conditions Δ*n* at 850 nm is larger which produces a slightly greater predicted *l*_*s*_*/l*_*s*,0_. This is consistent with the greater relative improvement in imaging depth observed at 850 nm.

In Fig. 4**e**, filled and open bars represent the calculated EAL and measured maximum imaging depth, respectively, before and after optical clearing. Before optical clearing, the experimentally measured maximum imaging depth was approximately twice the calculated EAL at both wavelengths, consistent with the results presented above. After 60 min of OCA treatment, however, the ratio decreased to approximately 1.3–1.35, which is below the expected range of approximately 1.5–2.5 for mouse liver samples. Based on the theoretical EAL for optimally cleared tissue, the theoretical imaging depth range would correspond to *∼*1 mm at 1300 nm. This suboptimal experimental result could arise from either (1) strong RI matching that reduces scattering but simultaneously substantially decreases the image-forming RI contrast, offsetting the benefit of reduced scattering, or (2) incomplete replacement of the tissue’s aqueous content with the OCA. In the latter case, the optimal-clearing assumption would overestimate the experimentally achieved EAL and inadequately represent the scattering properties of the partially cleared tissue.

To investigate this issue, we sought to alter the protocol to improve tissue clearing. If the limited imaging-depth-to-EAL-ratio with the OCA is due to a significant loss of contrast, then improving the clearing protocol would provide no additional benefits or may even further reduce contrast and imaging depth. If, instead, the tissue was not optimally cleared and sufficient subcellular RI contrast remains, then improving the clearing protocol should increase the imaging depth further to potentially 1 mm or more.

Clearing methods that exclusively rely on passive diffusion-driven transport require long clearing times that can range from several hours to days or more [41, 42]. Although previous tissue clearing studies have reported over 60% reductions in diffusion coefficients in various biological tissues when using water soluble dyes (e.g., tartrazine and fluorescein disodium), passive diffusion remains a dominant rate limiting factor [31, 43, 44]. Thus, we simply extended our protocol from 1 hour to 10 hours to achieve better clearing. And the results show remarkable improvements.

Figure 5**a** shows a 0.53 mm × 0.53 mm × 2.23 mm volume from mouse liver tissue imaged with S-qOBM after the 10 hour long clearing protocol, which shows markedly improved penetration depth. To illustrate the rich structural information contained within this dataset, a 55 *µ*m × 55 *µ*m tile was selected and visualized at increasing depths (Fig. 5**b**). Cell boundaries between individual hepatocytes and subnuclear features are clearly resolved at depths up to approximately 1,000 *µ*m. High-RI lipid droplets (white puncta/circles) remain readily identifiable to approximately 1,500 *µ*m, whereas nuclear morphology is well defined to approximately 1,250 *µ*m and remains discernible to depths of 1,500-1,700 *µ*m. Beyond this range, larger tissue structures remain visible; however, contrast from cellular and subcellular features progressively deteriorate beyond this point.

**Fig. 5.**
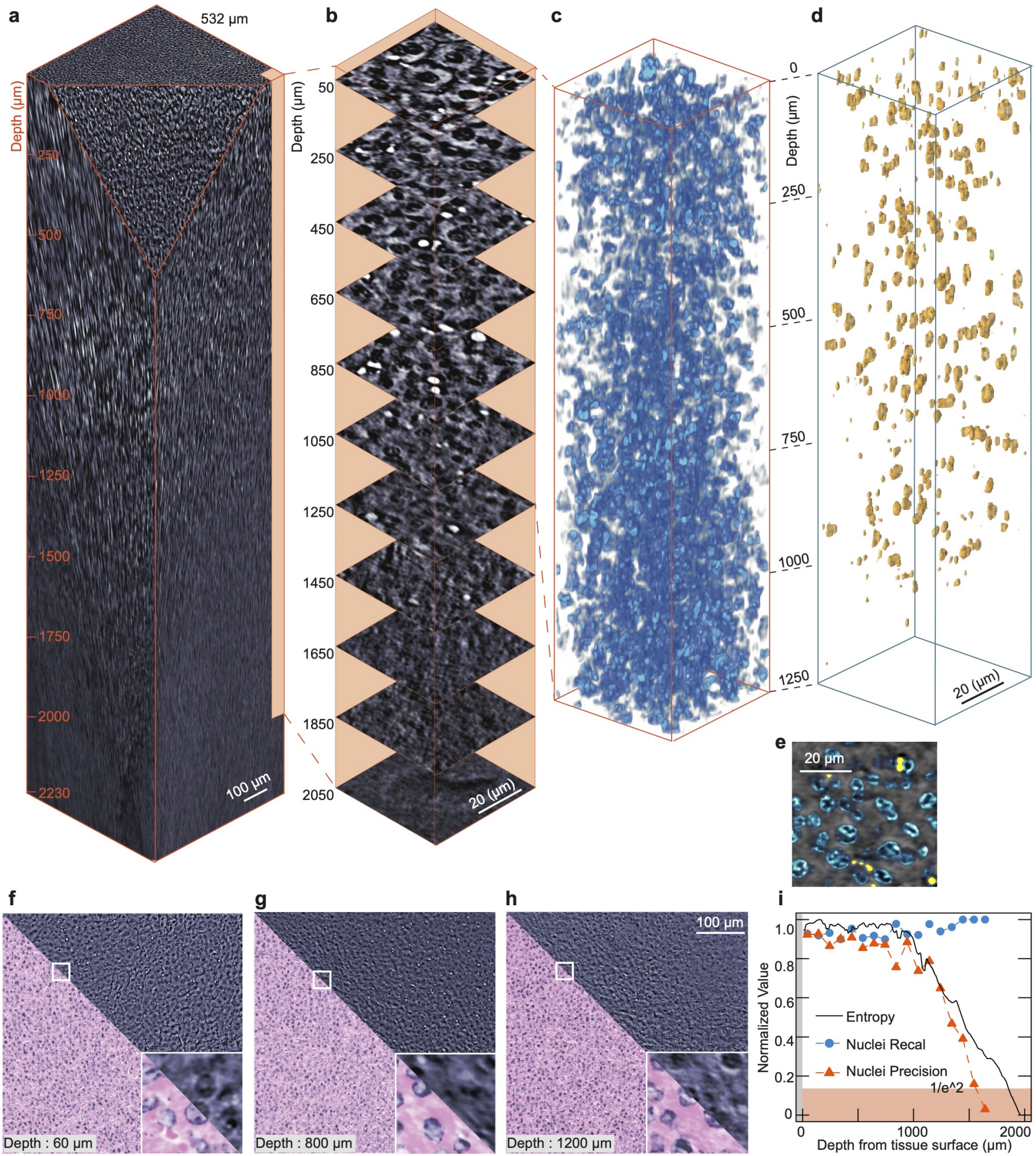
Mouse liver S-qOBM imaging with a 20× objective. **a** S-qOBM Phase volume from a 2.23 mm z-stack with a FOV of 0.532 mm by 0.532 mm at each depth. **b** 55 *µ*m *×* 55 *µ*m tiles selected from layers at depths ranging from 50 *µ*m to 2050 *µ*m, with 200 *µ*m between each layer. **c** and **d** show 3D reconstructions of segmented nuclei and lipids in the same volume, respectively. **e** A representative single-plain color map used for the segmentation in panels **c** and **d**. Panel **f, g**, and **h** show full-FOV images (532 *µ*m *×* 532 *µ*m) at depths of 60 *µ*m, 800 *µ*m and 1.2 mm. Half of the images show the phase image and the other half show virtual H&E derived from the phase images. **i**. Normalized image entropy (black solid line), virtual against manual nuclei recall (blue circles), and precision (orange triangles) as functions of imaging depth.

Figures 5**c** and 5**d** further highlight the subcellular detail provided at depth by segmenting key histological features, including cell nuclei and lipids, respectively. A merged segmentation map from a representative imaging plane is displayed in Fig. 5**e**. Nuclei were segmented from virtual fluorescence images generated solely from qOBM phase images, using a supervised neural network recently developed [45]. The network was originally trained on co-localized fluorescence and qOBM phase images of mouse brain tissue and was then adapted to mouse liver through transfer learning on a small dataset of approximately 100 annotated images. The resulting segmentation revealed a relatively uniform distribution of nuclei throughout the liver tissue, consistent with the known histological organization of healthy liver parenchyma. Lipid segmentation was performed in ImageJ using intensity-based thresholding, exploiting the high refractive index contrast of lipid-rich structures. Specifically, only pixels within the top 5% of the intensity distribution were retained, while all remaining pixels were set to zero. Owing to their strong RI contrast, lipid-rich structures could be readily segmented throughout the imaging volume, including at depths exceeding 1 mm.

Figures 5**f–h** show the full FOV at depths of 60 *µ*m, 800 *µ*m, and 1.2 mm, respectively. In particular, at 1.2 mm depth, structural information remains well preserved throughout the field of view, including subcellular structures, such as nuclei. Virtual H&E images derived from the phase images and nuclear segmentation are also shown. Specifically, the segmented nuclei are colorized in purple to simulate the hematoxylin stain, while the phase information is color mapped to pink to serve as the eosin-like counter stain [45]. The supervised approach enables virtual H&E with a supervised image translation model, minimizing the risk of hallucinating structures (see Supplementary Fig. S15) [45]. To quantify the accuracy of the segmentation, and evaluate the fidelity of subcellular detail with depth, we manually segmented nuclei from the central 400 × 400 pixels region and compared them with the network segmentation. Figure 5**i** shows the normalized image entropy, the nuclei segmentation recall, and the nuclei segmentation precision as functions of imaging depth, where recall and precision are computed by comparing the network predictions against manual annotations (see Supplementary S16 for details). The entropy remains relatively stable to a depth of approximately 1000 *µ*m. The precision of virtual nuclei segmentation follows the same trend, declining at a depth beyond 1000 *µ*m. This decline occurs because the number of manually segmented nuclei decreases as image quality degrades. In contrast, recall remains high throughout most of the imaging volume and even increases after *∼* 1.5 mm. This apparent increase reflects the diminishing number of manually segmented nuclei ground truth rather than improved network performance: as image quality degrades, fewer nuclei can be identified confidently by hand, and these nuclei are almost invariably detected by the network. We note that the close agreement between image entropy and segmentation precision supports the use of entropy as a biologically meaningful metric for imaging-depth determination. Furthermore, the near perfect segmentation precision observed up to approximately 1.2 mm indicates that the virtual H&E images, and subcellular histological content, remain highly reliable over this depth range and faithfully represent the underlying subcellular tissue structures. These subcellular structures remain visible up to *∼* 1.5 mm, in general agreement with the image entropy. A 3D visualization of the virtual H&E volume along this depth is presented in Supplementary Fig. S14. Together, the network segmentation, manual nuclei annotation validation, and visual inspection of subcellular features indicate that biologically meaningful contrast is preserved to depths of approximately 1.5 mm. In independent replicates of this experiment, imaging depths of 1.2 mm and 1.1 mm were observed (Supplementary Fig. S19 and S20, respectively), demonstrating the reproducibility of millimeter-scale imaging with NIR S-qOBM and optical clearing.

Using the numerically predicted Δ*n* of 0.069 at 1300 nm, the corresponding model-based *l*_*s*_ and EAL values are 490 *µ*m and *∼*461 *µ*m, respectively, for adequately cleared mouse liver tissue. Given the experimental imaging depth of 1.05–1.50 mm, the corresponding imaging-depth-to-EAL ratio ranges from 2.28 to 3.26. This range is higher than the range of approximately 1.5–2.5 previously observed in uncleared mouse liver tissue. However, a recent study reported a discrepancy between the refractive-index modulation numerically derived using the K–K relation, Δ*n*^*′*^, and the experimentally measured value at longer wavelengths [46]. This discrepancy was attributed to the incomplete wavelength range of the measured absorption spectrum and the nonlinear dependence of absorbance on concentration at high dye concentrations. Shabbir *et al*. reported that, for a 0.65 M tartrazine solution at 800 nm, the experimentally measured RI modulation was more than 20% larger than the numerical K–K-derived value [46] (Supplementary Section S9). Assuming a 20% upward correction to the K–K-derived Δ*n*^*′*^ at 1300 nm, *l*_*s*_ and EAL become 580 *µ*m and *∼*540 *µ*m, respectively. Thus, the corresponding imaging-depth-to-EAL ratio decreases to 1.94–2.78. Furthermore, assuming that imaging depth is limited only by scattering—which is reasonable given that imaging depth does not improve with increasing power above approximately 3–4 mW (Supplementary Fig. S3 and S4)—the imaging-depth-to-*l*_*s*_ ratio is 1.8–2.5. This is largely consistent with the imaging-depth-to-EAL ratio of uncleared tissue because the EAL values are dominated by scattering, such that EAL *≈ l*_*s*_.

## 3 Discussion

In this work, we have demonstrated that the imaging depth of qOBM can be substantially extended through the use of NIR illumination and optical clearing. The temporally reversed S-qOBM configuration integrates naturally with a conventional laser-scanning microscope (LSM) system and preserves the rich, label-free, quantitative phase contrast of qOBM. Across multiple wavelengths and tissue types, the maximum imaging depth consistently scaled with the EAL, reaching approximately 2 EALs in uncleared tissue. This relationship provides a practical framework for selecting illumination wavelengths and predicting qOBM performance in scattering specimens. At 1300 nm, S-qOBM resolved cellular structures at depths exceeding 500 µm, more than double the imaging depth achieved at 850 nm. Moreover, S-qOBM does not require ultrashort laser pulses and also requires substantially lower optical power than that needed to achieve a similar penetration depth with nonlinear deep-tissue imaging techniques, particularly those that are label-free. In fact, the approach is also suitable for wide-field qOBM, providing a pathway toward simpler and more accessible instrumentation.

Optical clearing with fluorescein, an FDA-approved dye, further increased the accessible imaging depth by reducing RI mismatch and tissue scattering. Following optical clearing, subcellular structures remained clearly visible to approximately 1.5 mm and larger tissue architectures were visible beyond 2 mm. The measured imaging depths after clearing were broadly consistent with the model’s predicted depth-to-EAL ratio, supporting the proposed relationship between tissue attenuation and qOBM penetration depth. However, in contrast to nonlinear microscopy, our results suggest that the imaging depth may not depend on absorption and thus ELA, but in fact it may only depend on scattering and *l*_*s*_. Additional studies using samples (or wavelengths) with higher absorption are needed to assess this dependence more definitively.

The resulting 3D phase data also supported virtual fluorescence and virtual H&E representations throughout much of the imaging volume. These transformations are derived directly from structural information in the phase images and therefore support the notion that the technique enables rich subcellular contrast at millimeter scales. Moreover, these representations provide complementary visualization with high contrast to important histological structures without physical staining, sectioning or other alterations associated with conventional histological staining. While the results presented here used excised tissues, fluorescein is FDA-approved for certain clinical applications in-vivo [32], which paves a path towards millimeter-scale qOBM imaging with subcellular resolution in clinical applications.

Several opportunities remain for further improvement. The present study was limited to wavelengths of 1300 nm and below by the available laser source. Extension into the 1500–1700 nm range or even longer wavelengths is expected to provide additional gains. However, water absorption, detector sensitivity, and spatial resolution will need to be considered jointly when moving to longer illumination wavelengths. Clearing performance could also be further optimized. Using the 1 hour clearing protocol, we observed that the RI enhancement produced by fluorescein was larger at 850 nm than at 1300 nm because the former is closer to the absorption resonance of fluorescein. Consequently, dyes with strong absorption bands in the red/NIR region are expected to improve performance. The diffusion time of the dye is another factor that should be optimized to fully take advantage of the optical clearing effect while maintaining practical clearing times. Our 10-hour clearing protocol is not practical for potential in-vivo applications but clearly shows the substantial potential of combining NIR illumination with optical clearing for deep tissue imaging with qOBM.

It is important to note that the source of phase contrast for qOBM is based on RI variations, which is also what gives rise to scattering. We have shown here that small changes in RI can produce substantial differences in imaging depth. This explains why longer illumination wavelengths, which experience reduced scattering, and optical clearing, which reduces RI mismatch, significantly improve imaging depth instead of significantly worsening contrast. However, it then follows that at some point, with additional index matching, RI/phase contrast would diminish so much that the benefits to imaging depth and contrast/information content would be negated. But such a limit has not yet been observed. This suggests that the fundamental limit of the penetration depth of qOBM has likely not been reached and could still be significantly improved beyond the unprecedented *∼*1.5-2 mm reported here.

In conclusion, these results establish NIR qOBM with optical clearing as a promising strategy for 3D tissue imaging at millimeter-scale depths with subcellular contrast. The method can be implemented on existing laser-scanning platforms, including confocal microscopy and MPM, as well as in a wide-field configuration. qOBM’s unique ability to enable clear visualization of cellular and subcellular structures in epi-mode with endogenous RI contrast now at millimeter-scale depths and without the need for ultrashort-pulsed lasers, could have profound implications in biology, medicine, and other fields.

## 4 Methods

### 4.1 Sample preparation

Animal organs were obtained following euthanasia performed as part of unrelated IACUC-approved studies. No animals were euthanized specifically for this work, and all tissues would otherwise have been discarded. Samples were harvested from mice aged 8–32 weeks. Imaging was performed within 2 h of dissection, except for liver samples subjected to the 10-h clearing protocol. Mouse liver samples were imaged directly from the intact tissue surface, whereas the excised mouse brains were opened to expose the cortical tissue for imaging.

### 4.2 qOBM

The qOBM system consisted of two pairs of 850 nm LEDs (Luxeon) that were coupled to four multitude fibers (Thorlabs, 0.5 NA). The fibers were fixed into a customized holder attached to the imaging objective (Nikon, S Plan Fluor 20×, 0.45 NA or Nikon, S Plan Fluor 60×, 0.7 NA)(Fig. 1**b**). Photons delivered from each fiber undergo thousands of scattering events, and some eventually turn around to produce trans-illumination at the focal plane of the imaging system [5]. Lateral variations in RI redirect photons towards or away from the acceptance angels of the objective, defined by its NA, encoding RI information in the intensity of light. A sCMOS camera (pco.edge) with a 75 mm tube lens was used to capture the image. The four fibers were arranged 90 degrees apart, with each pair positioned diametrically opposite across the objective. This configuration ensured that the four captured images contained illumination from two sets of opposing oblique angles that are orthogonal to each other (Fig. 1**c**).

Differential phase contrast (DPC) images were calculated as follows: first, each image was normalized to remove variations originating from differences in LED intensity. Then, the images from each pair of diametrically opposed illuminations were subtracted and normalized:

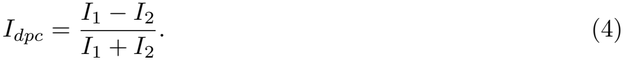

qOBM quantifies the oblique back-illumination DPC images, by deconvolving the acquired DPC images using the transfer function of the system, which requires knowledge the pupil function of the system, *P*, as well as the ensemble-averaged angular distribution of light at the focal plane, *S* [4, 14]. *P* is known and given by the numerical aperture (NA) of the objective. *S* can be determined through Monte Carlo simulation of photon scattering [47, 48] or by direct measurement [6]. For the optically cleared tissue, *S* was measured experimentally following established protocols [6]. This distribution, together with the pupil function of the system, *P*, allows the calculation of the transfer function, *C*_*dpc*_ [14, 49].

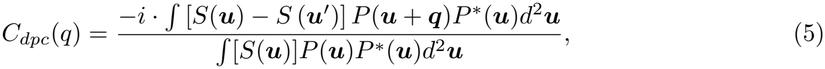

where **q** are the spatial frequencies, and **u** = [*u*_*x*_, *u*_*y*_] and **u**^*′*^ = [ −*u*_*x*_, *u*_*y*_] are dummy integration variable. Finally, quantitative phase images can be recovered using well-established deconvolution methods such as Tikhonov deconvolution:

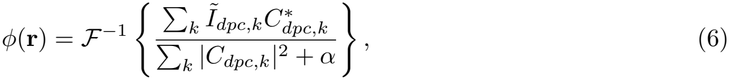

where *ϕ*(**r**) is the final phase image, *α* is a regularization term, and *k* = 1, 2 for the two orthogonal DPC images with horizontal and vertical differential phase contrast. Supplementary Fig. S1 shows the difference in image quality between qOBM, OBM, and bright field images (obtained by the sum of the two opposing illumination acquisitions).

### 4.3 Scanning-qOBM system

This method combines a commercial laser-scanning microscope (Thorlabs Bergamo II) with a temporally reversed qOBM configuration (Fig. 1**a**). The system is driven by a tunable femtosecond laser (Spectra-Physics InSight X3) operating over the 650–1300 nm wavelength range. The emitted laser pulses have a duration of 120 fs and a repetition rate of 80 MHz. The pulses are then temporally stretched using a pulse stretcher window (N-SF11, Newlight) before entering the scanning system. In this configuration, photons entering the tissue undergo a scattering process similar to that in qOBM, just in reverse (from the objective to the fibers). The emitted light is collected by four 1.5 mm multimode fibers (Thorlabs, FP1500ERT, 0.5 NA), arranged 90 degrees apart, with each pair positioned diametrically opposite. Each fiber is coupled to an amplified InGaAs photodetector (Thorlabs, PDA20CS2). The output voltage signals are digitized using an analog-to-digital converter (ADC, AlazarTech, ATS9440) and analyzed with Bergamo Multiphoton Microscopy software (ThorlmageLS), yielding four raw images. These images are then processed using the same reconstruction algorithms as qOBM to recover quantitative phase images.

The acquisition rate, or fps, is determined by the scan configuration of the Bergamo imaging system. Throughout this work, pixel dwell times of 1 or 2 *µ*s were typically used to maintain sufficient SNR. Under a representative configuration employing a 512 × 512 pixel resolution, bidirectional scanning, and a FOV of 266 *µ*m, acquisition rates of up to *∼*4 fps can be achieved.

### 4.4 Optical clearing protocol using fluorescein disodium solution

The OCA solution was prepared by dissolving 1.335 g of fluorescein disodium salt (Thermo Scientific Chemicals, J61549.22; molecular weight, 376.28 g mol^−1^; assay, ≥90% on a dry basis) in 3.00 mL of deionized water. This composition corresponds to approximately 30% (w/w) fluorescein disodium. After accounting for the volume expansion upon dissolution, the nominal concentration was approximately 0.94 M. The solution was mixed periodically to facilitate dissolution and incubated for 10 min in a laboratory oven preheated to 40 ^*°*^C. After complete dissolution, the solution was allowed to cool naturally to room temperature and was subsequently stored at room temperature protected from light. For the 1-h clearing protocol, tissue samples were immersed in the solution and occasionally agitated. For the 10-h clearing protocol, samples were immersed in the solution and stored in the dark at room temperature without further intervention before imaging.

## 5 Author contributions

KZ and FER conceived the study and designed the system. KZ performed experiments, analyzed the data, and developed theoretical models. ZL contributed to simulations, data analysis, and figure preparation. SB contributed to sample preparation and figure preparation. JC contributed to sample preparation and system design. GH provided practical and theoretical guidance on optical clearing. FER supervised the project, and secured funding. KZ and FER wrote the manuscript. All authors reviewed and approved the final manuscript.

## 6 Acknowledgments

We acknowledge funding from the National Institute of General Medical Sciences (R35GM147437); Georgia Institute of Technology; St Jude Children’s Research Hospital.

## References

[1] Park, Y., Depeursinge, C. & Popescu, G. Quantitative phase imaging in biomedicine. Nature Photonics 12, 578–589 (2018). URL 10.1038/s41566-018-0253-x.

[2] Serafini, C. E., Song, H., Platt, M. O. & Robles, F. E. Analysis of structural effects of sickle cell disease on brain vasculature of mice using three-dimensional quantitative phase imaging. Journal of Biomedical Optics 28, 096501 (2023). URL 10.1117/1.JBO.28.9.096501.

[3] Ledwig, P., Sghayyer, M., Kurtzberg, J. & Robles, F. E. Dual-wavelength oblique back-illumination microscopy for the non-invasive imaging and quantification of blood in collection and storage bags. Biomed. Opt. Express 9, 2743–2754 (2018). URL https://opg.optica.org/boe/abstract.cfm?URI=boe-9-6-2743.

[4] Ledwig, P. & Robles, F. E. Quantitative 3d refractive index tomography of opaque samples in epimode. Optica 8, 6–14 (2021). URL https://opg.optica.org/optica/abstract.cfm?URI=optica-8-1-6.

[5] Ford, T. N., Chu, K. K. & Mertz, J. Phase-gradient microscopy in thick tissue with oblique back-illumination. Nature Methods 9, 1195–1197 (2012). URL 10.1038/nmeth.2219.

[6] Li, Z. et al. Experimental assessment of the optical transfer function for quantitative oblique back illumination microscopy (qobm). Opt. Express 33, 5088–5098 (2025). URL https://opg.optica.org/oe/abstract.cfm?URI=oe-33-3-5088.

[7] Bouma, B. E. et al. Optical coherence tomography. Nature Reviews Methods Primers 2, 79 (2022). URL 10.1038/s43586-022-00162-2.

[8] Levine, A. & Markowitz, O. Introduction to reflectance confocal microscopy and its use in clinical practice. JAAD Case Reports 4, 1014–1023 (2018). URL https://www.sciencedirect.com/science/article/pii/S2352512618302807.

[9] Zhou, K. C., Qian, R., Dhalla, A.-H., Farsiu, S. & Izatt, J. A. Unified k-space theory of optical coherence tomography. Adv. Opt. Photon. 13, 462–514 (2021). URL https://opg.optica.org/aop/abstract.cfm?URI=aop-13-2-462.

[10] Casteleiro Costa, P. et al. Single capture quantitative oblique back-illumination microscopy.bioRxiv (2025). URL https://www.biorxiv.org/content/early/2025/08/01/2025.07.29.667497.

[11] Guang, Z. et al. Label-free, real-time, in vivo optical biopsy with a handheld quantitative phase microscope. bioRxiv (2025). URL https://www.biorxiv.org/content/early/2025/09/20/2025.09.17.675943.

[12] Costa, P. C. et al. Functional imaging with dynamic quantitative oblique back-illumination microscopy. Journal of Biomedical Optics 27, 066502 (2022). URL 10.1117/1.JBO.27.6.066502.

[13] Serafini, C. et al. Longitudinal and continuous label-free monitoring of glioblastoma patient-derived tumor spheroid treatment response using quantitative oblique back illuminationmicroscopy (2025).

[14] Ledwig, P. & Robles, F. E. Epi-mode tomographic quantitative phase imaging in thick scat-tering samples. Biomed. Opt. Express 10, 3605–3621 (2019). URL https://opg.optica.org/boe/abstract.cfm?URI=boe-10-7-3605.

[15] Wang, M. et al. Comparing the effective attenuation lengths for long wavelength in vivo imaging of the mouse brain. Biomed. Opt. Express 9, 3534–3543 (2018). URL https://opg.optica.org/boe/abstract.cfm?URI=boe-9-8-3534.

[16] Wang, T. & Xu, C. Three-photon neuronal imaging in deep mouse brain. Optica 7, 947–960 (2020). URL https://opg.optica.org/optica/abstract.cfm?URI=optica-7-8-947.

[17] Cho, Y.-C. et al. Long-wavelength oblique back-illumination microscopy for deep in vivo imaging. Biomed. Opt. Express 17, 294–304 (2026). URL https://opg.optica.org/boe/abstract.cfm?URI=boe-17-1-294.

[18] Mertz, J., Gasecka, A., Daradich, A., Davison, I. & Coté, D. Phase-gradient contrast in thick tissue with a scanning microscope. Biomedical optics express 5, 407–416 (2014).

[19] Zhao, K. et al. Shaked, N. T. & Hayden, O. (eds) Scanning-quantitative oblique back-illumination microscopy with optical clearing for deep tissue imaging. (eds Shaked, N. T. & Hayden, O.) Label-free Biomedical Imaging and Sensing (LBIS) 2026, Vol. PC13863, PC138630S. International Society for Optics and Photonics (SPIE, 2026). URL 10.1117/12.3078094.

[20] Sakadžić, S. et al. Multi-photon microscopy with a low-cost and highly efficient cr:licaf laser. Opt. Express 16, 20848–20863 (2008). URL https://opg.optica.org/oe/abstract.cfm?URI=oe-16-25-20848.

[21] Denk, W., Strickler, J. H. & Webb, W. W. Two-photon laser scanning fluorescence microscopy. Science 248, 73–76 (1990). URL https://www.science.org/doi/abs/10.1126/science.2321027.

[22] Kobat, D., Horton, N. G. & Xu, C. In vivo two-photon microscopy to 1.6-mm depth in mouse cortex. Journal of Biomedical Optics 16, 106014 (2011). URL 10.1117/1.3646209.

[23] Hell, S. W. et al. Three-photon excitation in fluorescence microscopy. Journal of Biomedical Optics 1, 71–74 (1996). URL 10.1117/12.229062.

[24] Horton, N. G. et al. In vivo three-photon microscopy of subcortical structures within an intact mouse brain. Nature Photonics 7, 205–209 (2013). URL 10.1038/nphoton.2012.336.

[25] Wilson, R. H., Flanagan, C. L. & Mycek, M.-A. How sensitive is the reduced scattering coefficient to changes in specific micro-scale biophysical properties of tissue scatterers? Opt. Lett. 51, 865–868 (2026). URL https://opg.optica.org/ol/abstract.cfm?URI=ol-51-4-865.

[26] Prahl, S. miepython: A python library for mie scattering calculations (2026). URL https://github.com/scottprahl/miepython.

[27] Parsa, P., Jacques, S. L. & Nishioka, N. S. Optical properties of rat liver between 350 and 2200 nm. Appl. Opt. 28, 2325–2330 (1989). URL https://opg.optica.org/ao/abstract.cfm?URI=ao-28-12-2325.

[28] Kleinfeld, D. & Denk, W. in Two-photon imaging of neocortical microcirculation (eds Yuste, R., Lanni, F. & Konnerth, A.) Imaging Neurons: A Laboratory Manual 23.21–23.15 (Cold Spring Harbor Laboratory Press, Cold Spring Harbor, NY, 2000).

[29] Theer, P., Hasan, M. T. & Denk, W. Two-photon imaging to a depth of 1000 µm in living brains by use of a ti:al2o3 regenerative amplifier. Opt. Lett. 28, 1022–1024 (2003). URL https://opg.optica.org/ol/abstract.cfm?URI=ol-28-12-1022.

[30] Costa, P. C. et al. Towards in-vivo label-free detection of brain tumor margins with epi-illumination tomographic quantitative phase imaging. Biomed. Opt. Express 12, 1621–1634 (2021). URL https://opg.optica.org/boe/abstract.cfm?URI=boe-12-3-1621.

[31] Ou, Z. et al. Achieving optical transparency in live animals with absorbing molecules. Science 385, eadm6869 (2024). URL https://www.science.org/doi/abs/10.1126/science.adm6869.

[32] Crunkleton, V. & Hong, G. In vivo tissue clearing with tartrazine and other dye molecules. Communications Biology 9, 895 (2026). URL 10.1038/s42003-026-10610-4.

[33] Wigner, E. P. Lower limit for the energy derivative of the scattering phase shift. Phys. Rev. 98, 145–147 (1955). URL https://link.aps.org/doi/10.1103/PhysRev.98.145.

[34] Sai, T., Saba, M., Dufresne, E. R., Steiner, U. & Wilts, B. D. Designing refractive index fluids using the kramers–kronig relations. Faraday Discuss. 223, 136–144 (2020). URL 10.1039/D0FD00027B.

[35] Callaway, J. P. et al. Tartrazine-enabled enhanced image depth penetration with quantitative oblique back-illumination microscopy. Opt. Lett. 51, 4072–4075 (2026). URL https://opg.optica.org/ol/abstract.cfm?URI=ol-51-15-4072.

[36] Narawane, A. et al. Optical clearing with tartrazine enables deep transscleral imaging with optical coherence tomography. Journal of Biomedical Optics 29, 120501 (2024). URL 10.1117/1.JBO.29.12.120501.

[37] Trout, R. et al. Optical coherence tomography with fluorescein optical clearing for transscleral image guidance. bioRxiv (2025). URL https://www.biorxiv.org/content/early/2025/07/05/2025.07.01.661162.

[38] Hale, G. M. & Querry, M. R. Optical constants of water in the 200-nm to 200-µm wavelength region. Appl. Opt. 12, 555–563 (1973). URL https://opg.optica.org/ao/abstract.cfm?URI=ao-12-3-555.

[39] Du, H., Fuh, R.-C. A., Li, J., Corkan, L. A. & Lindsey, J. S. Photochemcad: A computer-aided design and research tool in photochemistry. Photochemistry and Photobiology 68, 141–142 (1998).

[40] Dixon, J. M., Taniguchi, M. & Lindsey, J. S. Photochemcad 2. a refined program with accompanying spectral databases for photochemical calculations. Photochemistry and Photobiology 81, 212–213 (2005).

[41] Kim, K. et al. A novel protein-preserving passive tissue clearing approach using sodium cholate and urea for whole-organ imaging. Experimental & Molecular Medicine 57, 2292–2304 (2025). URL 10.1038/s12276-025-01550-w.

[42] Molina, L. M. et al. Liverclear: A versatile protocol for mouse liver tissue clearing. STAR Protocols 3, 101178 (2022). URL https://www.sciencedirect.com/science/article/pii/S2666166722000582.

[43] Carneiro, I., Carvalho, S., Henrique, R., Oliveira, L. M. & Tuchin, V. V. A robust ex vivo method to evaluate the diffusion properties of agents in biological tissues. Journal of Biophotonics 12, e201800333 (2019). URL https://onlinelibrary.wiley.com/doi/abs/10.1002/jbio.201800333.

[44] Price, H. C., Mattsson, J. & Murray, B. J. Sucrose diffusion in aqueous solution. Phys. Chem. Chem. Phys. 18, 19207–19216 (2016). URL 10.1039/C6CP03238A.

[45] Li, Z. et al. Supervised 3d virtual fluorescence and pseudo-h&e staining of fresh bulk tissues via multimodal qobm and fluorescence microscopy (2026). URL 10.64898/2026.10.21.760751.

[46] Shabbir, M. W., Biswas, S., Kajla, R., Nadella, S. & Ou, Z. Designing refractive index fluids of food dye for light propagation through scattering media. MRS Communications 15, 432–440 (2025). URL 10.1557/s43579-025-00729-6.

[47] Wang, L., Jacques, S. L. & Zheng, L. Mcml—monte carlo modeling of light transport in multi-layered tissues. Computer Methods and Programs in Biomedicine 47, 131–146 (1995). URL https://www.sciencedirect.com/science/article/pii/016926079501640F.

[48] Fang, Q. & Boas, D. A. Monte carlo simulation of photon migration in 3d turbid media accelerated by graphics processing units. Opt. Express 17, 20178–20190 (2009). URL https://opg.optica.org/oe/abstract.cfm?URI=oe-17-22-20178.

[49] Tian, L. & Waller, L. Quantitative differential phase contrast imaging in an led array microscope. Opt. Express 23, 11394–11403 (2015). URL https://opg.optica.org/oe/abstract.cfm?URI=oe-23-9-11394.

