## Supplementary Information for "Quantitative phase imaging beyond 1 mm in bulk tissue with near-infrared scanning-qOBM and optical clearing"

*Corresponding author(s). E-mail(s): francisco.robles@stjude.org;

### Supplementary information

#### S1. Comparison between qOBM, OBM and pseudo-brightfield for mouse liver imaging

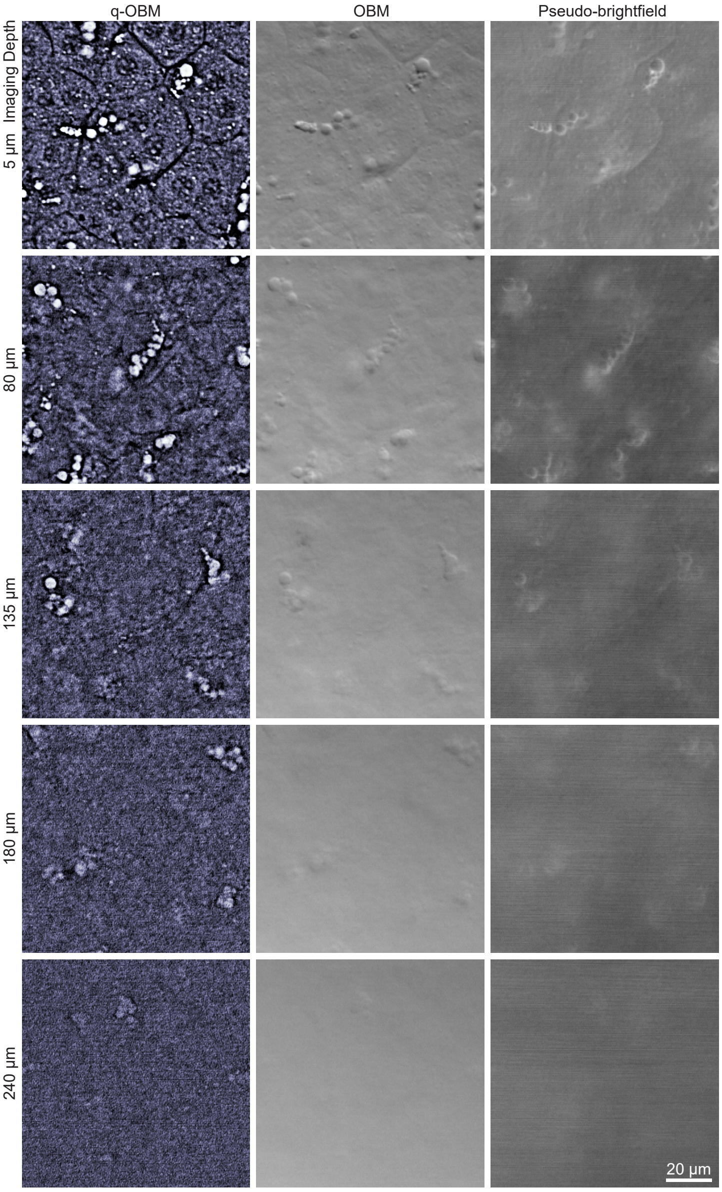


**Fig. S1 | Comparison between qOBM, OBM and pseudo-brightfield.** From left to right, the figure compares qOBM, OBM, and pseudo-brightfield images of ex-vivo mouse liver tissue taken with 850 nm illumination. Compared with OBM and pseudo-brightfield imaging, qOBM provides substantially improved contrast of cellular and subcellular structures across the investigated imaging depths. At each depth, four raw images containing distinct phase information were acquired. The qOBM image was reconstructed by deconvolving all four raw images, whereas the OBM image was generated from the difference between two raw images acquired with opposite phase contrast. The pseudo-brightfield image was obtained by summing all four raw images.

#### S2. Lateral and axial resolution of S-qOBM using a 20× objective

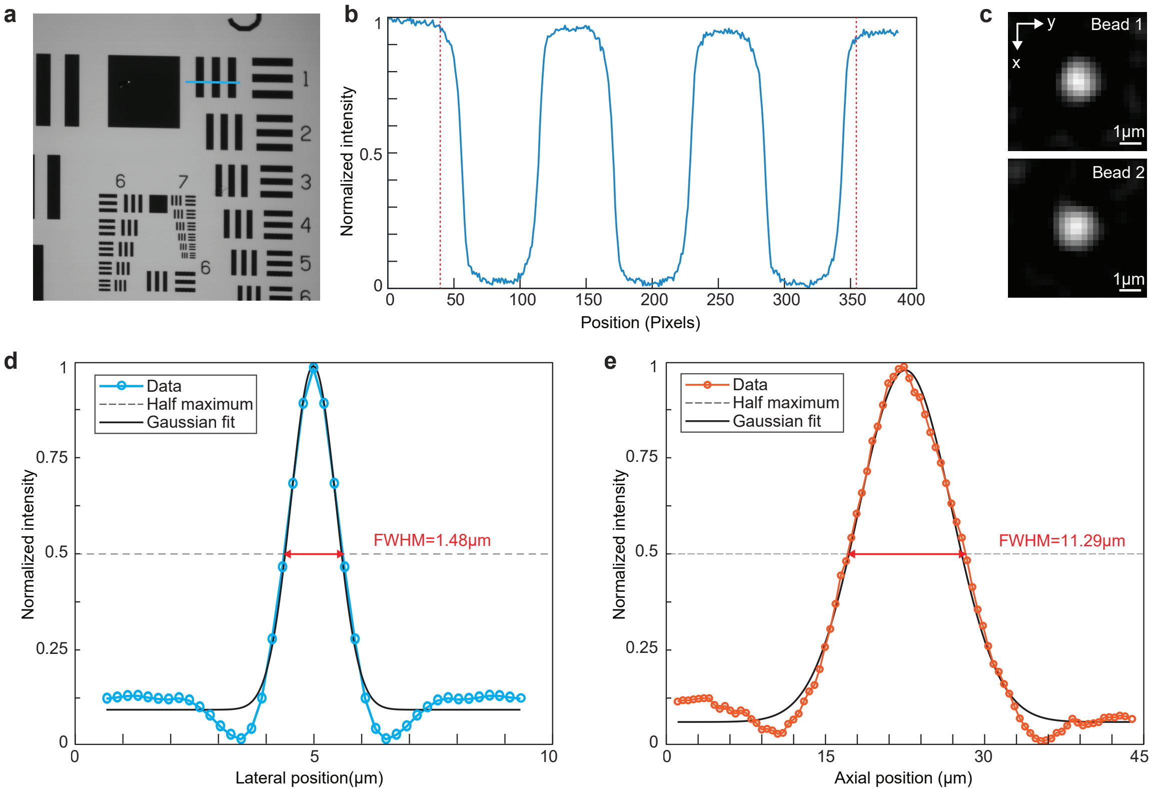


**Fig. S2 | Lateral and axial resolution of S-qOBM using a 20× objective.** **a**, USAF resolution target image acquired with S-qOBM at a scan size of 2048 × 2048 pixels. **b**, Intensity profile across the region indicated in **a**, yielding a pixel size of 0.27 $\mu$m per pixel. **c**, Representative images of two 0.2 $\mu$m diameter non-fluorescent microspheres used for lateral resolution characterization. **d**, Lateral point-spread function obtained from bead measurements, yielding a lateral resolution (full width at half maximum, FWHM) of 1.48 $\mu$m. **e**, Axial point-spread function measured from a z-stack of a 0.2 $\mu$m diameter microsphere acquired with a 0.5 $\mu$m axial step size, yielding an axial resolution of 11.29 $\mu$m.

#### S3. Power dependence of S-qOBM using a 20× objective

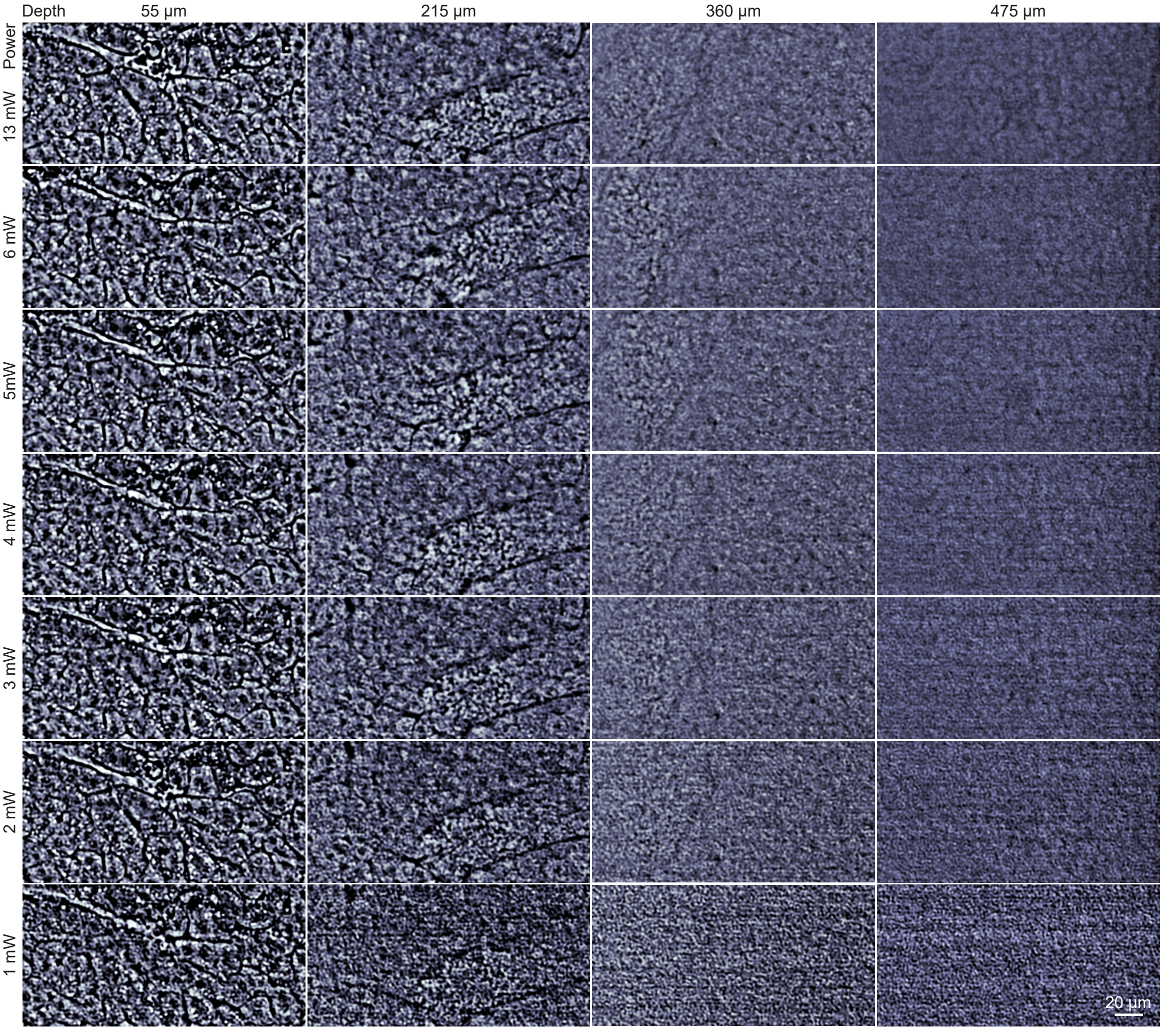


**Fig. S3 | Power dependence of S-qOBM using a 20× objective.** Ex-vivo S-qOBM imaging of mouse liver tissue was performed at 1300 nm using different excitation powers. A 200 $\mu$m × 100 $\mu$m region was selected from a 532 $\mu$m × 532 $\mu$m field of view (1948 × 1948 pixels). At a depth of 215 $\mu$m, blood vessels remained clearly visible at powers above 2 mW. At 360 $\mu$m, red blood cells on the left side of the image became discernible at powers exceeding 3 mW. At greater imaging depths, the improvement in signal-to-noise ratio (SNR) obtained by increasing the excitation power from 6 to 13 mW was less pronounced than that observed between 1 and 6 mW. Imaging was performed using a Nikon S Plan Fluor 20×, 0.45 NA objective.

#### S4. Power dependence of S-qOBM using a 60× objective

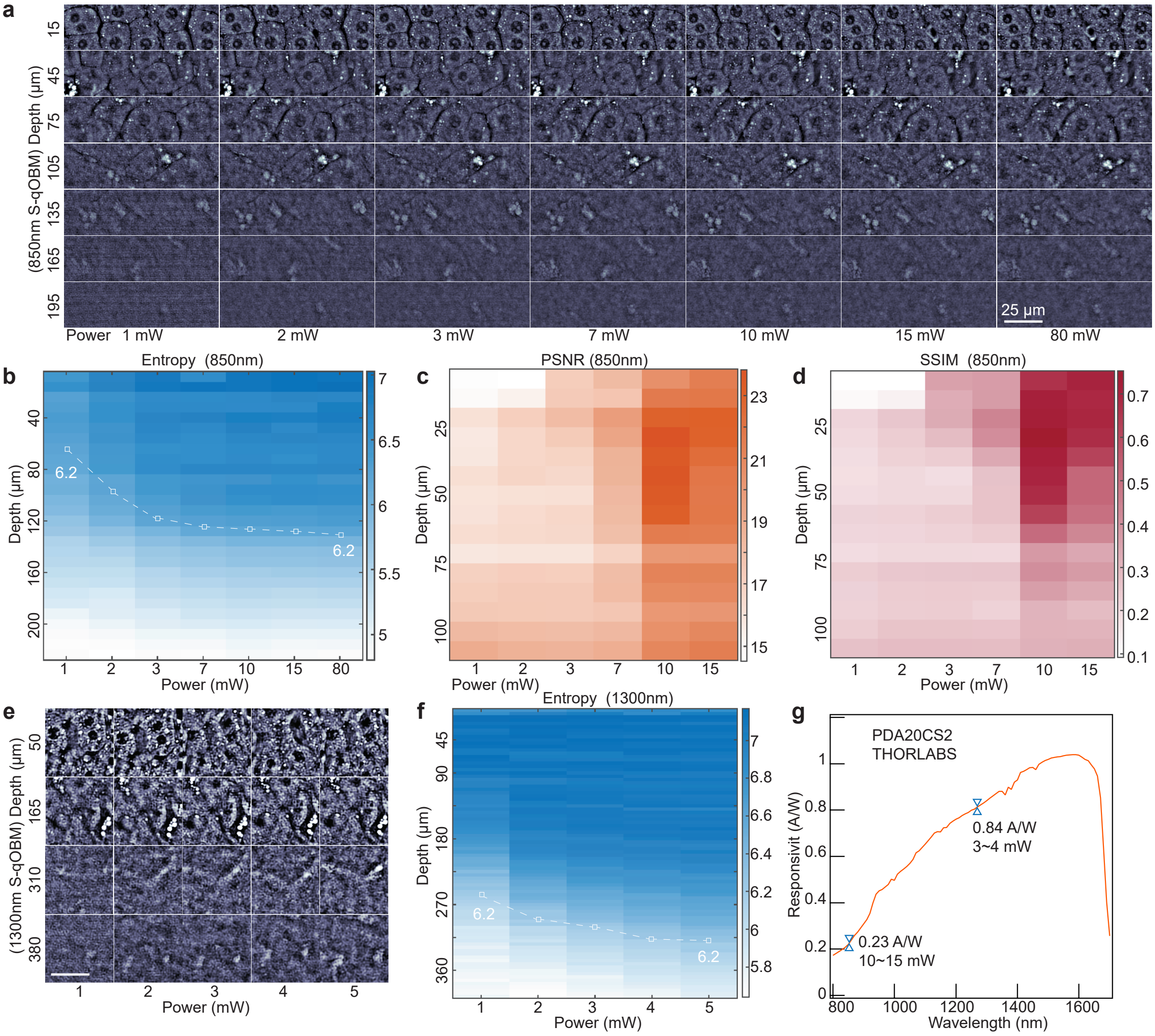


**Fig. S4 | Power dependence of S-qOBM using a 60× objective.** Experiment was performed using a 60×, 0.75 NA objective at various powers, with a 200 $\mu$m × 200 $\mu$m FOV. Panel **a** shows phase images acquired with 850 nm wavelength light. Panel **b**, **c** and **d** present the entropy, peak signal-to-noise ratio (PSNR) and structural similarity index measure(SSIM) calculated from phase images. Panel **e** and **f** show the phase images acquired with 1300 nm illumination and the corresponding entropy analysis. Scale bar 25 $\mu$m. Panel **g** displays the responsivity (**R**) of photodetector used in this experiment [1].

In panel **a**, at different depths, images obtained under relatively low illumination power (1-3 mW) show slightly compromised contrast compared to images acquired with 80 mW. But as the illumination power (**P**) exceeds 10 mW, further increases in intensity have less impact on improving image quality (see comparison between the last two columns). This result can also be quantitatively assessed from entropy, PSNR and SSIM. Then entropy decay shown in panel **b** indicates that the decay rate slows as the power increases. The same trend is observed for PSNR in panel **c** and SSIM in panel **d**, with both parameters increasing at higher illumination intensities. Note that the images acquired at 80 mW are used as ground truth to calculate PSNR and SSIM. Based on the result, when imaging with 850 nm, an illumination power of 10–15 mW is sufficient. Although high power (80 mW) slightly improves the parameters, the effect is no longer critical, and the lower illumination required helps prevent tissue photodamage. Under 1300 nm illumination, the phase images shown in panel **e** and corresponding entropy decay shown in panel **f** demonstrate that 3–4 mW illumination is sufficient, with further increases in power resulting in diminishing returns. The power requirements for this experiment match the responsivity curve in panel **g**: at 850 nm, where **R** is relatively low, greater illumination is needed, whereas at 1300 nm, where **R** is higher, lower intensity is sufficient. This also serves as a guide for the following wavelength-dependent S-qOBM experiments, where at different wavelengths the illumination power was adjusted according to **R** so that the product of **R** and **P** remained constant.

#### S5. Quantification of the scattering mean free path $l_s$ Mie theory in a tissue mimicking model

The wavelength-dependent scattering mean free path used in this work was calculated numerically using the publicly available Python implementation of Mie theory, *miepython* (https://github.com/scottprahl/miepython) [2]. Polystyrene microspheres suspended in water were used as tissue models because their optical scattering properties closely resemble those of biological tissue and have been widely adopted in previous studies [3]. Additional studies employing similar approaches can also be found in the literature [4].

##### Part 1. Mie theory implementation

*miepython* library used for the simulations provides the full Mie theory solution [2], including the scattering efficiency ($Q_{sca}$), anisotropy factor ($g$), scattering cross section ($\sigma_s$), scattering coefficient ($\mu_s$), reduced scattering coefficient ($\mu_s'$) and scattering mean free path ($l_s$) of the microsphere models used in this study.

##### Part 2. Wavelength-dependent refractive indices

It should be noted that, in Mie Theory, $g$ is determined by both the relative refractive index ($m$)

$$m = \frac{n_{\text{scatter}}}{n_{\text{med}}}, \tag{1}$$

where $n_{\text{scatter}}$ and $n_{\text{med}}$ are the refractive indices of the scatterer and surrounding medium, respectively, and the size parameter $x$, a dimensionless quantity defined as

$$x = \frac{2\pi r}{\lambda_{\text{med}}} = \frac{2\pi r n_{\text{med}}}{\lambda}, \tag{2}$$

where $r = d/2$ is the radius of the microsphere and $\lambda$ and $\lambda_{\text{med}}$ are the wavelengths of light in vacuum and in the surrounding medium, respectively. For a microsphere suspension model, both the refractive index of the scatterers, $n_{\text{scatter}}$ (or $n_p$), and that of the surrounding medium, $n_{\text{med}}$ (or $n_w$), are required.

The refractive index spectra of water ($n_w$, blue curve) and polystyrene ($n_p$, red curve) are shown in Fig. S5. The water refractive index spectrum was obtained by fitting the tabulated refractive index data reported by Hale and Querry [5] using a shape-preserving spline interpolation. Published $n_p$ data, which is available over the wavelength range of 436–1052 nm [6], was extrapolated to 1300 nm by fitting the Sellmeier equation.

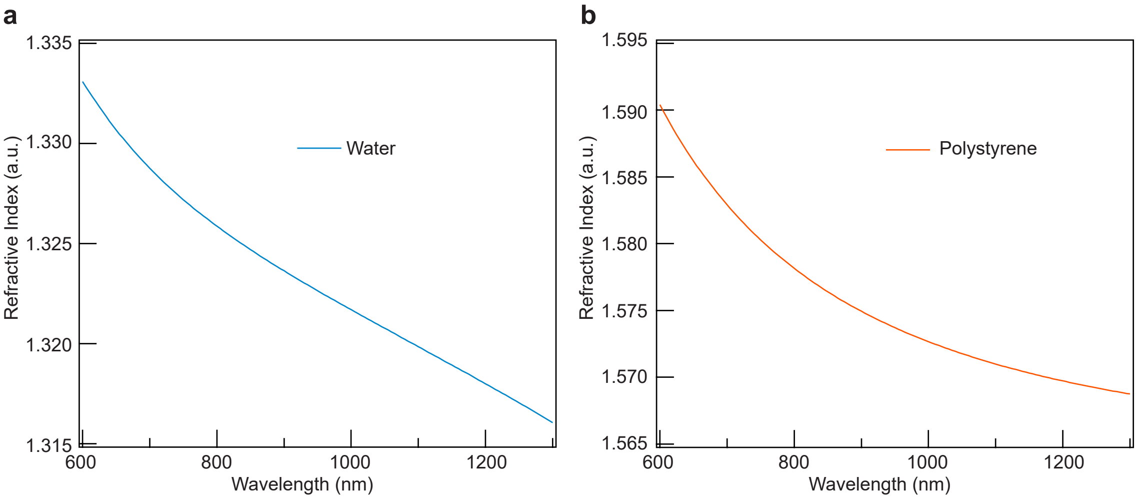


**Fig. S5 | Both the refractive-index spectra of water and polystyrene exhibit a monotonic decrease with increasing wavelength.** **a**, water ($n_w$); **b**, polystyrene ($n_p$) [5, 6].

#### Part 3. Construction and calibration of brain and liver models

For the mouse brain model, several studies have demonstrated that a suspension of 1 $\mu$m polystyrene microspheres at a concentration of $5.4 \times 10^9$ beads/mL can reproduce the optical scattering properties of brain tissue [7].

As discussed previously, Mie calculations depend critically on the refractive indices of both the scatterers ($n_{\text{scatter}}$) and the surrounding medium ($n_{\text{med}}$). However, wavelength-dependent refractive index spectra used in the study by Horton et al. were not reported [7]. When the refractive index data described in Part 2 were incorporated into the Mie calculations, together with 1 $\mu$m polystyrene microspheres at a concentration of $5.4 \times 10^9$ beads/mL, as reported by Horton et al. [7], the calculated scattering coefficients differed from those reported for the mouse brain model. Therefore, the diameter of the microsphere was adjusted to reproduce the measured broadband scattering properties. The optimized diameter was found to be 1.02 $\mu$m for the mouse brain model. The resulting scattering spectrum shows good agreement with that reported by Horton et al., as shown in Fig. S6.

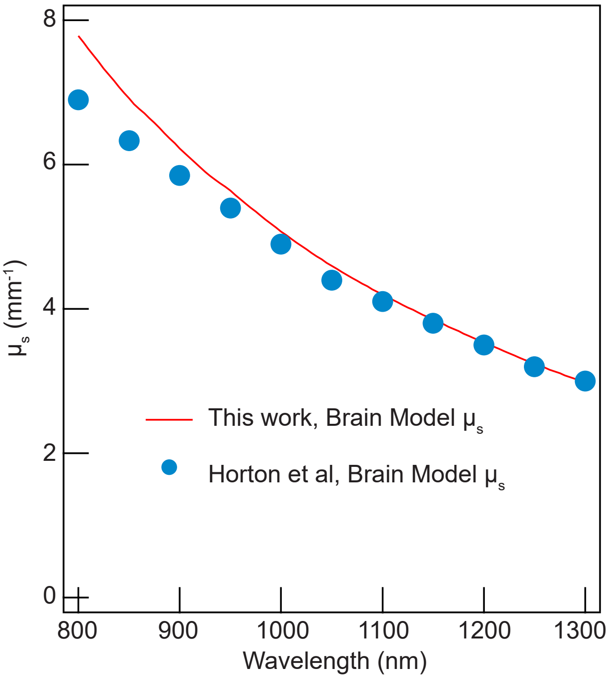


**Fig. S6 | Comparison of scattering coefficients for the mouse brain model.** The blue circles represent the scattering coefficients ($\mu_s$) of mouse brain cortex extracted from the scattering length ($l_s = 1/\mu_s$) data reported by Horton et al. [7]. The orange solid line represents the scattering coefficients calculated using Mie theory for the mouse brain model constructed from polystyrene microspheres with an optimized diameter of 1.02 $\mu$m. Good agreement is observed between the two datasets, particularly within the 900–1300 nm wavelength range of interest.

A similar procedure was applied to experimentally measured mouse liver optical-property data to construct the corresponding liver model. The scattering coefficient ($\mu_s$) and anisotropy factor ($g$) reported by Parsa *et al.* [8] were used as the target values of the model. As summarized in Table 1, the scattering coefficient decreases from approximately 15 mm$^{-1}$ at 600 nm to approximately 5 mm$^{-1}$ at 1300 nm, while the anisotropy factor remains between 0.91 and 0.95.

The resulting mouse liver model, with an optimized bead diameter of 1.09 $\mu$m, closely reproduce the experimentally measured mouse liver scattering properties over the wavelength range of interest. A comparison between the calculated scattering properties of the liver model and the experimental data reported by Parsa *et al.* [8] is shown in Fig. S7. Good agreement was obtained for both the scattering coefficient ($\mu_s$) and anisotropy factor ($g$), with deviations generally remaining below 10% across the investigated wavelength range.

| Wavelength (nm) | $\mu_s$ ($mm^{-1}$) | $g$ |
|---|---|---|
| 600 | 15.0 | 0.95 |
| 640 | 14.5 | 0.95 |
| 680 | 13.0 | 0.95 |
| 720 | 11.5 | 0.95 |
| 760 | 10.0 | 0.94 |
| 800 | 9.0 | 0.94 |
| 840 | 8.5 | 0.94 |
| 880 | 7.0 | 0.93 |
| 920 | 7.5 | 0.93 |
| 960 | 6.5 | 0.93 |
| 1000 | 6.8 | 0.93 |
| 1040 | 6.3 | 0.93 |
| 1080 | 6.0 | 0.92 |
| 1120 | 5.8 | 0.92 |
| 1160 | 5.5 | 0.92 |
| 1200 | 5.2 | 0.92 |
| 1240 | 4.8 | 0.92 |
| 1280 | 4.6 | 0.91 |
| 1300 | 4.5 | 0.91 |

**Table 1** | Scattering coefficient ($\mu_s$) and anisotropy factor ($g$) of rat liver from the measurements of Parsa *et al.* [8].

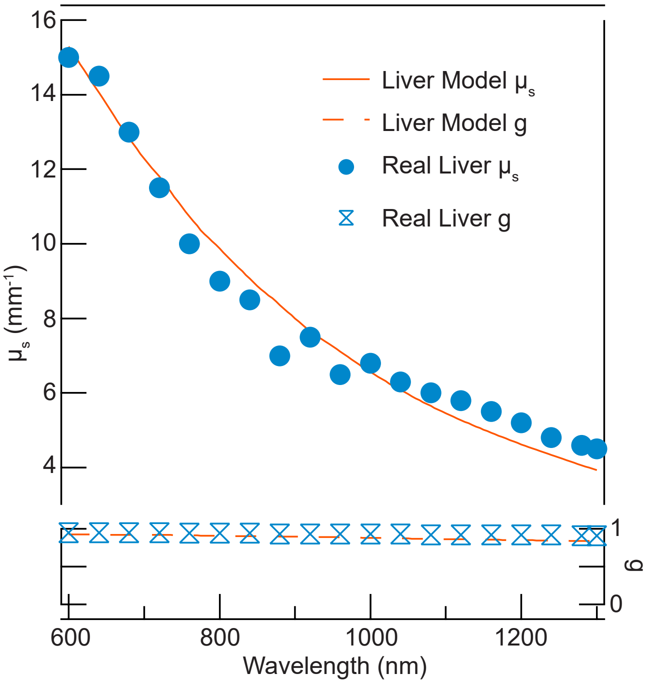


**Fig. S7** | **Comparison between the calculated optical scattering properties of the liver model and experimentally measured liver data.** The blue circular and hollow hourglass markers represent the experimentally measured scattering coefficient ($\mu_s$) and anisotropy factor ($g$), respectively, reported by Parsa *et al.* and listed in Table 1 [8]. The orane solid and dashed lines represent the corresponding $\mu_s$ and $g$ values calculated using the mouse liver model composed of 1.09 $\mu$m polystyrene microspheres. Good agreement is observed between the experimental measurements and model predictions for both $\mu_s$ and $g$ across the investigated wavelength range.

#### S6. Calculation of the effective attenuation length ($l_e$)

The effective attenuation length is given by

$$l_e = (\frac{1}{l_s} + \frac{1}{l_a})^{-1}, \tag{3}$$

where $l_s$ denotes the scattering mean free path calculated above, and $l_a$ represents the absorption mean free path, defined as the average distance traveled by a photon before an absorption event occurs. Given that the water content of typical biological tissue is approximately 70% [9], absorption in the wavelength region investigated in this study (800–1300 nm) is primarily dominated by water molecules. The absorption mean free path, $l_a$, is inversely proportional to the absorption coefficient $\mu_a$. It can be calculated from the imaginary part of the refractive index (or extinction coefficient) $k$ of the medium. The extinction coefficient $k$ of water was obtained from the measurements reported by Kou *et al.* [10]. Specifically,

$$\mu_a = \frac{4\pi k}{\lambda}, \tag{4}$$

where $\lambda$ is the wavelength of light in vacuum. The corresponding absorption mean free path is calculated as $l_\alpha = 1/\mu_a$. Similarly, the scattering mean free path and the effective attenuation length are given by $l_s = 1/\mu_s$ and $l_e = 1/\mu_e$, respectively. For consistency with the previous section, the absorption coefficient ($\mu_a$), scattering coefficient ($\mu_s$), and effective attenuation coefficient ($\mu_e$) spectra of the mouse liver and mouse brain models are shown in Fig. S8**a,b**, respectively.

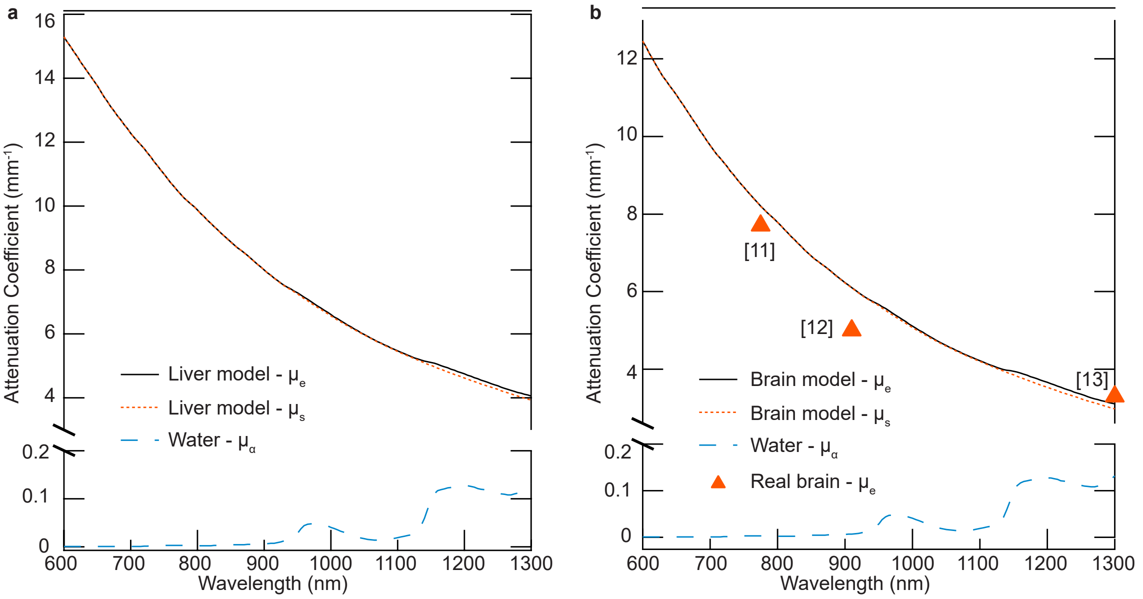


**Fig. S8** | **Wavelength-dependent attenuation coefficients for model mouse liver and brain.** **a** Attenuation spectrum of the mouse liver model, showing the absorption attenuation coefficient of water ($\mu_a$, blue dashed line), the scattering coefficient of the mouse brain model ($\mu_s$, orange dotted line), and the combined effective attenuation coefficient ($\mu_e$, black solid line). **b**, Attenuation spectrum of the mouse brain model, showing the absorption coefficient of water ($\mu_a$, blue dashed line), the scattering coefficient of the mouse liver model ($\mu_s$, orange dotted line), and the combined effective attenuation coefficient ($\mu_e$, black solid line). The orange triangles represent effective attenuation coefficients calculated from experimentally reported effective attenuation lengths (EALs) of mouse brain [11–13].

As shown in Fig. S8**a**, the contribution of water absorption ($\mu_a$, blue dashed curve) to the effective attenuation coefficient ($\mu_e$, black solid curve) of the liver model is relatively small throughout the investigated wavelength range. Although water absorption increases with wavelength, the corresponding attenuation coefficient remains below 0.2 $mm^{-1}$. In contrast, the scattering coefficient ($\mu_s$, orange dotted curve) remains substantially larger, indicating that attenuation in the liver model is dominated by scattering rather than absorption. A similar trend is observed for the brain model

(Fig. S8**b**). The effective attenuation coefficient closely follows the scattering coefficient over the entire wavelength range. The calculated effective attenuation coefficient also agrees well with the values derived from the effective attenuation lengths reported experimentally of the mouse brain tissue (orange triangles) [11–13].

#### S7. Wavelength dependence of mouse liver S-qOBM using a 20× objective

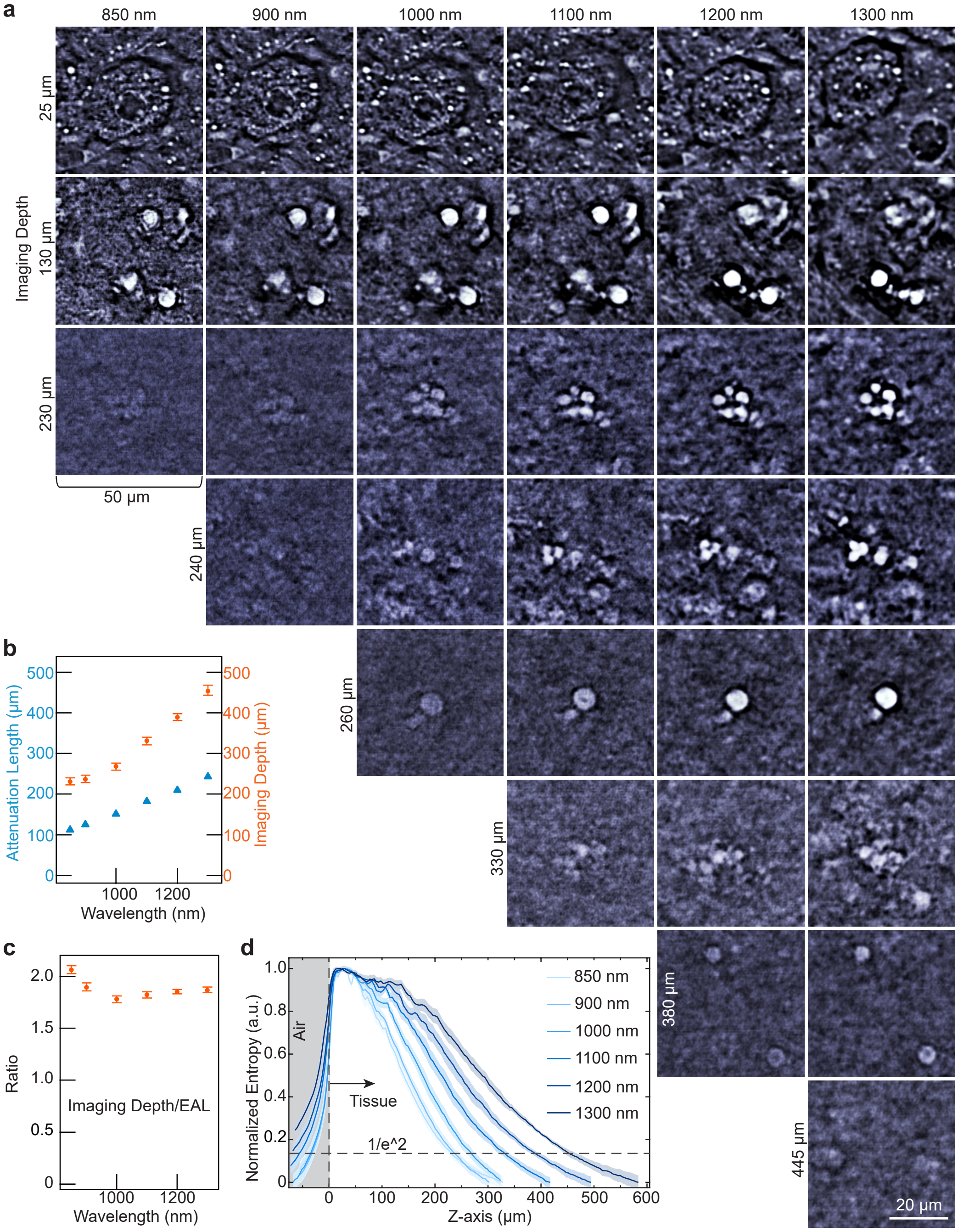


**Fig. S9 | Wavelength-dependent penetration depth in mouse liver a**, Phase images from cross-sections of mouse liver acquired at various depths using different wavelengths with a 20× objective. A 50 $\mu$m × 50 $\mu$m tile was selected from a 532 $\mu$m × 532 $\mu$m FOV. **b**, ELA (blue triangles) calculated by from Eq. (3), and maximum imaging depth (orange circles) obtained at different wavelengths. **c**, Ratio of imaging depth to the EAL across wavelengths. **d**, Normalized entropy as a function of imaging depth. Solid curves and shaded regions represent the mean and ±1 standard deviation across nine image tiles, respectively. Maximum imaging depths and their uncertainties were determined from the $1/e^2$ threshold crossings of the mean entropy and its standard-deviation bounds, respectively.

At each imaging depth, entropy was calculated for nine equally sized tiles covering the FOV, and the mean and standard deviation were determined across these tiles. For each wavelength, the maximum imaging depth was defined as the depth at which the mean normalized entropy decreased to

$1/e^2$ of its maximum value. The lower and upper limits of the imaging-depth error bars were determined from the depths at which the lower and upper bounds of the shaded region, corresponding to the mean entropy plus and minus one standard deviation, respectively, crossed the same threshold. The imaging-depth-to-EAL ratio and its uncertainty were calculated using the corresponding imaging-depth values.

#### S8. Optical dispersion in the single oscillator Lorentz model

For an electromagnetic field propagating through a linear dielectric medium, the electric displacement is

$$\mathbf{D} = \epsilon_0 \mathbf{E} + \mathbf{P} = \epsilon_0 \left(1 + \tilde{\chi}\right) \mathbf{E} = \epsilon_0 \tilde{\epsilon}_r \mathbf{E}, \tag{5}$$

where $\epsilon_0$ is the vacuum permittivity, $\mathbf{P}$ is the polarization density, and $\tilde{\chi}$ and $\tilde{\epsilon}_r = 1 + \tilde{\chi}$ are the complex electric susceptibility and complex relative permittivity, respectively. For simplicity, a single bound-electron resonance is considered. The displacement $\mathbf{r}$ of an electron with charge $-e$ and mass $m$ under an applied electric field obeys

$$m\ddot{\mathbf{r}} + m\Gamma\dot{\mathbf{r}} + m\omega_0^2 \mathbf{r} = -e\mathbf{E}, \tag{6}$$

where $\omega_0$ is the resonance angular frequency and $\Gamma$ is the damping rate. Under the weak-damping approximation, $\Gamma$ approximately corresponds to the full width at half maximum (FWHM) of the absorption resonance when both quantities are expressed in angular-frequency units. Assuming harmonic time dependence of the form $\mathbf{E}(t) = \mathbf{E}_0 e^{-i\omega t}$ and $\mathbf{r}(t) = \mathbf{r}_0 e^{-i\omega t}$, Eq. (6) becomes

$$\left(\omega_0^2 - \omega^2 - i\Gamma\omega\right) \mathbf{r}_0 = -\frac{e}{m} \mathbf{E}_0. \tag{7}$$

The induced dipole moment is therefore

$$\tilde{\mathbf{p}} = -e\mathbf{r}_0 = \frac{e^2/m}{\omega_0^2 - \omega^2 - i\Gamma\omega} \mathbf{E}_0 = \tilde{\alpha}_{\text{pol}}(\omega) \mathbf{E}_0, \tag{8}$$

where $\tilde{\alpha}_{\text{pol}}(\omega)$ is the complex polarizability of a single oscillator. For an oscillator number density $N$, the polarization density is $\mathbf{P} = N\tilde{\mathbf{p}}$. Because $\mathbf{P} = \epsilon_0 \tilde{\chi} \mathbf{E}_0$, the complex susceptibility is

$$\tilde{\chi}(\omega) = \frac{N\tilde{\alpha}_{\text{pol}}(\omega)}{\epsilon_0} = \frac{\omega_p^2}{\omega_0^2 - \omega^2 - i\Gamma\omega}, \tag{9}$$

where

$$\omega_p^2 = \frac{Ne^2}{\epsilon_0 m}. \tag{10}$$

Accordingly, the complex relative permittivity is

$$\tilde{\epsilon}_r(\omega) = 1 + \tilde{\chi}(\omega) = 1 + \frac{\omega_p^2}{\omega_0^2 - \omega^2 - i\Gamma\omega} = \epsilon'(\omega) + i\epsilon''(\omega), \tag{11}$$

with

$$\epsilon'(\omega) = 1 + \frac{\omega_p^2 \left(\omega_0^2 - \omega^2\right)}{\left(\omega_0^2 - \omega^2\right)^2 + \Gamma^2\omega^2}, \tag{12}$$

$$\epsilon''(\omega) = \frac{\omega_p^2 \Gamma\omega}{\left(\omega_0^2 - \omega^2\right)^2 + \Gamma^2\omega^2}. \tag{13}$$

For a nonmagnetic medium, $\tilde{\mu}_r(\omega) \approx 1$, the complex RI is

$$\tilde{n}(\omega) = n'(\omega) + i\kappa(\omega) = \sqrt{\tilde{\epsilon}_r(\omega)\tilde{\mu}_r(\omega)} = \sqrt{\tilde{\epsilon}_r(\omega)}. \tag{14}$$

Thus,

$$n'(\omega) = \sqrt{\frac{\sqrt{\epsilon'^2(\omega) + \epsilon''^2(\omega)} + \epsilon'(\omega)}{2}}, \tag{15}$$

$$\kappa(\omega) = \sqrt{\frac{\sqrt{\epsilon'^2(\omega) + \epsilon''^2(\omega)} - \epsilon'(\omega)}{2}}. \tag{16}$$

The imaginary component $\kappa$ is related to the intensity absorption coefficient $\mu_a$ by

$$\mu_a(\omega) = \frac{2\omega}{c}\kappa(\omega) = \frac{4\pi}{\lambda}\kappa(\lambda). \tag{17}$$

In the weak-response limit, $|\tilde{\chi}| \ll 1$, the complex RI can be approximated as

$$\tilde{n}(\omega) = \sqrt{1 + \tilde{\chi}(\omega)} \approx 1 + \frac{\tilde{\chi}(\omega)}{2}. \tag{18}$$

The real and imaginary RI components then become

$$n'(\omega) \approx 1 + \frac{1}{2}\frac{\omega_p^2\left(\omega_0^2 - \omega^2\right)}{\left(\omega_0^2 - \omega^2\right)^2 + \Gamma^2\omega^2}, \tag{19}$$

$$\kappa(\omega) \approx \frac{1}{2}\frac{\omega_p^2\Gamma\omega}{\left(\omega_0^2 - \omega^2\right)^2 + \Gamma^2\omega^2}. \tag{20}$$

This derivation shows that dispersion, described by $n'$, and absorption, described by $\kappa$, arise from the same causal optical response [14]. More generally, $n'$ and $\kappa$ are related through the Kramers–Kronig relations, as discussed in the next section.

#### S9. Modifying RI based on Kramers–Kronig (K–K) relations

To evaluate the K–K integral, the imaginary component, $\kappa(\lambda)$, of the complex RI,

$$\tilde{n}(\lambda) = n'(\lambda) + i\kappa(\lambda), \tag{21}$$

was first determined from the measured absorption spectrum of fluorescein. According to the Beer–Lambert attenuation law,

$$I(\lambda) = I_0(\lambda)e^{-\mu_a(\lambda)l}, \tag{22}$$

where $I_0(\lambda)$ and $I(\lambda)$ are the incident and transmitted intensities, respectively, $l$ is the optical path length, and $\mu_a(\lambda)$ is the absorption coefficient. The absorbance is defined as

$$\text{Abs}(\lambda) = -\log_{10}\left[\frac{I(\lambda)}{I_0(\lambda)}\right]. \tag{23}$$

Combining Eqs. (22) and (23) gives

$$\mu_a(\lambda) = \frac{\ln(10)\,\text{Abs}(\lambda)}{l} = \frac{2.303\,\text{Abs}(\lambda)}{l}. \tag{24}$$

When $l$ is expressed in centimeters, $\mu_a$ is obtained in $\text{cm}^{-1}$. According to the Beer–Lambert law,

$$\text{Abs}(\lambda) = \epsilon(\lambda)Cl, \tag{25}$$

where $\epsilon(\lambda)$ is the wavelength-dependent molar extinction coefficient of fluorescein obtained from the PhotochemCAD spectral database [15, 16], and $C$ is the molar concentration. In this study, a 0.94 M fluorescein disodium solution was used for optical clearing. The corresponding imaginary RI component was calculated as

$$\kappa(\lambda) = \frac{\mu_a(\lambda)\lambda}{4\pi} = \frac{\ln(10)\,\epsilon(\lambda)C\lambda}{4\pi}. \tag{26}$$

Here, $\lambda$ must be expressed in units consistent with those used for $\mu_a^{-1}$; for example, when $\mu_a$ is expressed in $\text{cm}^{-1}$, $\lambda$ must be expressed in centimeters.

According to the principle of causality, the real and imaginary components, $n'(\lambda)$ and $\kappa(\lambda)$, of the complex RI are intrinsically linked through the K–K relations. The wavelength-dependent RI increment induced by fluorescein, $\Delta n'(\lambda)$, was therefore calculated from the fluorescein-derived imaginary RI spectrum, $\kappa(\lambda)$, as

$$\Delta n'(\lambda) = \frac{2}{\pi}\mathcal{P}\int_0^{\infty} \frac{\kappa(\lambda')}{\lambda'\left[1 - (\lambda'/\lambda)^2\right]}\,d\lambda', \tag{27}$$

where $\mathcal{P}$ denotes the Cauchy principal value. Here, $\Delta n'(\lambda)$ represents the fluorescein-induced increment in the real RI associated with the reference absorption spectrum. The RI of the fluorescein disodium solution can be expressed as

$$n'_{\text{solution}}(\lambda) = n'_{\text{water}}(\lambda) + \Delta n'(\lambda) + n'_{\text{dye}}(\lambda), \tag{28}$$

where $n'_{\text{water}}(\lambda)$ is the wavelength-dependent RI of water [5], $\Delta n'(\lambda)$ is the contribution calculated from the K–K relations, and $n'_{\text{dye}}(\lambda)$ accounts for the small offset that results from using a truncated absorption spectrum in the K–K numerical evaluation. Although inclusion of $n'_{\text{dye}}(\lambda)$ improves the calculated RI, neglecting this term can still provide a useful estimate [17].

Equation (27) was numerically evaluated in MATLAB to obtain the wavelength-dependent refractive index increment induced by fluorescein disodium salt dissolved in water. An increment of 0.069 was obtained at 1300 nm for a 0.94 M fluorescein disodium solution (orange curve in Fig. S10). The RI spectrum corresponding to a 0.40 M fluorescein disodium solution is shown as the blue curve, demonstrating that the refractive index can be further tuned by adjusting the dye concentration. The small peak at 720 nm arises from the finite wavelength range of the fluorescein extinction-coefficient data, which extends from 220 to 720 nm. Because the K–K integral ideally requires the complete spectrum, truncation introduces a boundary artifact at 720 nm.

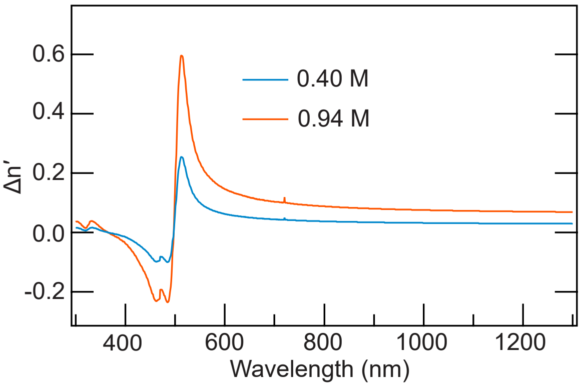


**Fig. S10** | **Refractive-index increment from K–K relation.** The RI increment, $\Delta n'$, exhibits a Cauchy-like decay at longer wavelengths, enabling concentration-dependent RI tuning [17, 18]. At 1300 nm, the 0.40 M and 0.94 M solutions yielded increments of 0.029 and 0.069, respectively.

However, a recent study reported a discrepancy at longer wavelengths between the refractive-index modulation derived using the K–K relations, $\Delta n'$, and the experimentally measured value [19]. As shown in Fig. 2c of Shabbir *et al.* [19], for a 0.65 M tartrazine solution at 800 nm, the K–K-derived $\Delta n'$ is approximately 0.07, whereas the value measured by ellipsometry is approximately 0.09. Thus, the experimentally measured value is approximately 29% larger than the K–K-derived value. The discrepancy was attributed to the incomplete wavelength range of the measured absorption spectrum and the nonlinear dependence of absorbance on concentration at high dye concentrations. Similar concentration-dependent non-ideal behavior may occur in fluorescein solutions, as sodium fluorescein has been shown to undergo self-aggregation [20, 21].

To validate the MATLAB program used to evaluate Eq. (27), we applied it to a hypothetical absorbing molecule in water described by Crunkleton *et al.* [14], which illustrates the relationship between absorption and RI modulation. The wavelength range was extended from 200–800 nm in the original code to 200–1300 nm, as shown in Fig. S11**a**. The real component of the complex RI, $\Re(\tilde{n})$ or $n'$, exhibits characteristic dispersive behavior that extends beyond $\sim$750 nm, where the absorption becomes weak.

Here, because Eq. (27) yields the $n'$ change, rather than the absolute $n'$, the validation was performed by comparing the $\Delta n'$ spectrum obtained directly from the published reference data [14] with that reconstructed numerically using our MATLAB implementation of Eq. (27). Because the K–K relation determines the RI dispersion only up to an arbitrary additive constant, both spectra were referenced to their values at the starting wavelength of the spectrum (200 nm) before comparison. This offset removal does not alter the wavelength dependence of the RI dispersion and enables a direct comparison between the two methods. As shown in Fig. S11**b**, excellent agreement is observed between the two spectra, confirming the accuracy of the numerical implementation used to evaluate Eq. (27).

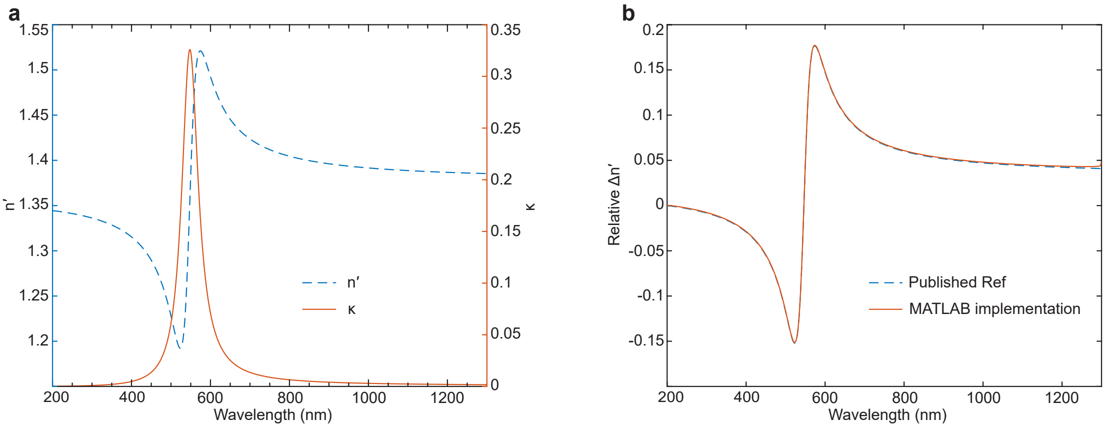


**Fig. S11 | Validation of the MATLAB implementation used to evaluate K–K relation. a** Real ($n'$, blue dashed) and imaginary ($\kappa$, orange solid) components of the complex refractive index for a simulated absorbing molecule in water adapted from the example provided by Crunkleton *et al.* [14]. **b** Comparison between the relative RI change, $\Delta n' - \Delta n'(200\ \mathrm{nm})$, obtained from the reference dataset (blue dashed) and that reconstructed numerically using our MATLAB implementation of Eq. (27) (orange solid). The nearly perfect overlap between the two curves confirms the accuracy of the numerical procedure used to evaluate Eq. (27).

#### S10. Mie-Theory Analysis of the Optical-Cleared Liver model

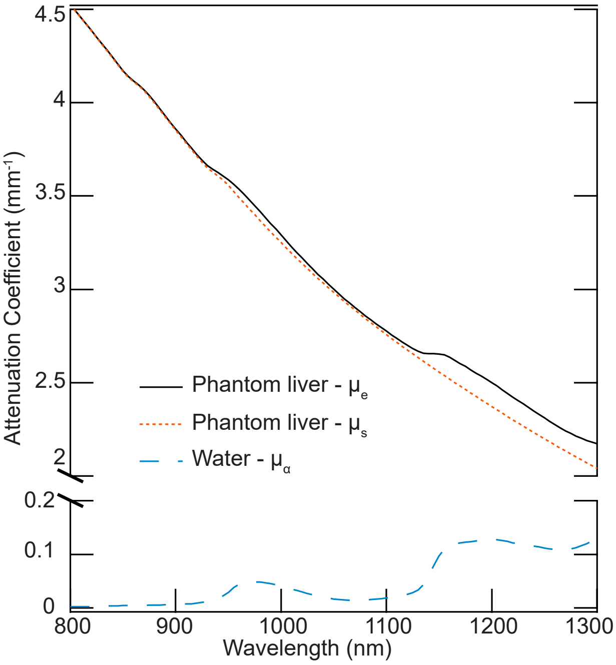


**Fig. S12 | Attenuation spectra of the mouse liver model after optical clearing.** The absorption coefficient of water ($\mu_a$, blue dashed line), the scattering coefficient of the optically cleared liver model ($\mu_s$, orange dotted line), and the effective attenuation coefficient ($\mu_e$, black solid line) are shown. The overall spectral trend is similar to that of the native liver model. However, both $\mu_s$ and $\mu_e$ are substantially reduced following optical clearing throughout the investigated wavelength range.

The model developed for numerically assessing the scattering and absorption properties of liver, combined with the K-K relations-derived refractive index of fluorescein allows us to now model the optically cleared tissue. As shown in Fig. S12, optical clearing substantially reduces the attenuation coefficient across the entire wavelength range of interest. Compared with the native liver model (Fig. S8**a**), the overall spectral trend remains unchanged, with attenuation decreasing monotonically with increasing wavelength. However, the effective attenuation coefficient ($\mu_e$) decreases by more than 50% throughout the 800–1300 nm range. Similar to the native model, the effective attenuation coefficient closely follows the scattering coefficient ($\mu_s$), indicating that optical attenuation remains predominantly governed by scattering rather than absorption after optical clearing. Nevertheless, the relative contribution of water absorption increases following optical clearing, resulting in a larger separation between the effective attenuation coefficient ($\mu_e$) and the scattering coefficient ($\mu_s$), particularly at longer wavelengths.

#### S11. Sensitivity of scattering to refractive index tuning.

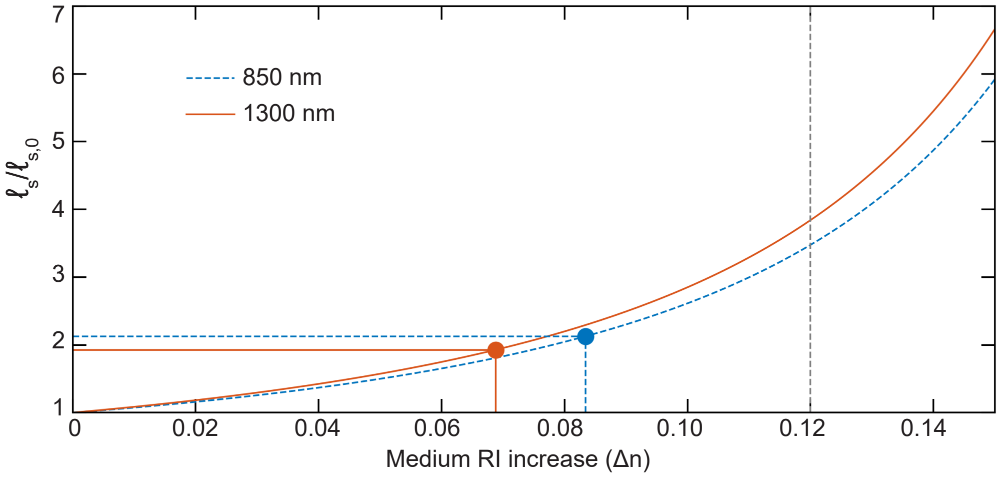


**Fig. S13 | Scattering mean free path as a function of refractive-index tuning.** Mie-theory calculations of the normalized scattering mean free path, $\ell_s/\ell_{s,0}$, as a function of the increase in the surrounding medium refractive index, $\Delta n$, for a suspension of 1.09-$\mu$m polystyrene microspheres (liver model) at 850 nm and 1300 nm. Here, $\ell_s$ denotes the scattering mean free path after increasing the medium refractive index, and $\ell_{s,0}$ denotes the scattering mean free path in the original medium (water). Small increases in refractive index produce disproportionately large increases in the scattering mean free path by reducing the refractive-index mismatch between the microspheres and the surrounding medium. The refractive-index increases are $\Delta n = 0.084$ at 850 nm and $\Delta n = 0.069$ at 1300 nm, as indicated by the blue dashed and orange solid guide lines, respectively. The gray vertical dashed line indicates that, if an increase of $\Delta n = 0.12$ could be achieved using an appropriate dye, $\ell_s$ at 1300 nm would increase by approximately fourfold relative to $\ell_{s,0}$ These results illustrate how relatively modest refractive-index changes can substantially reduce scattering and increase the effective attenuation length, thereby contributing to the large improvements in imaging depth observed experimentally.

#### S12. Virtual H&E from S-qOBM imaging of an adult mouse liver after optical clearing

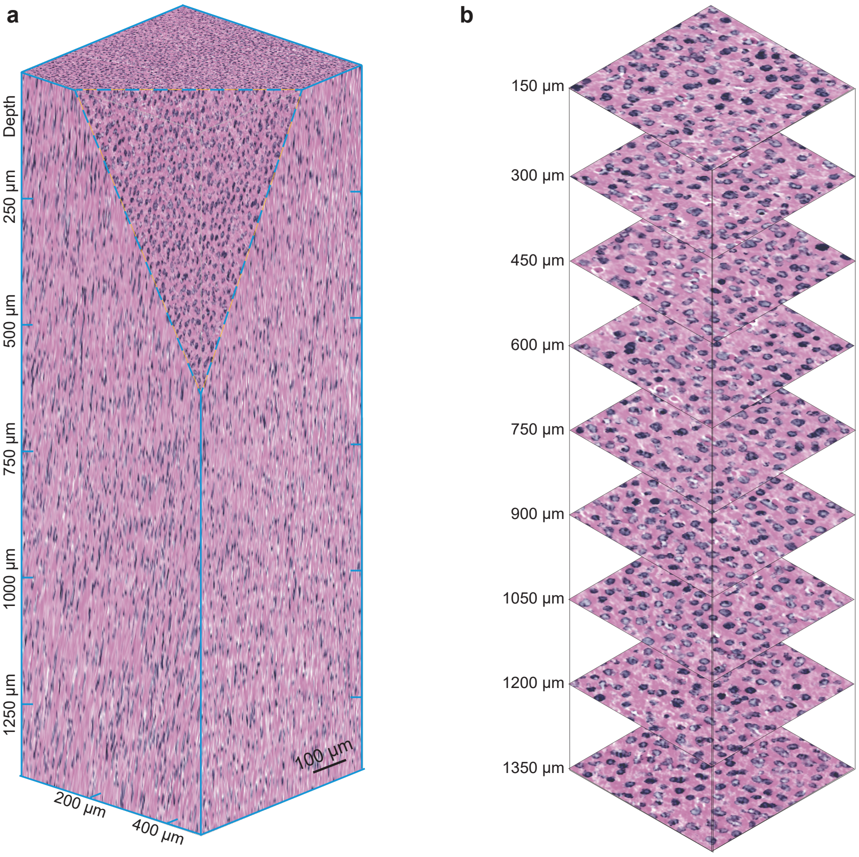



**Fig. S14 | Virtual H&E from S-qOBM imaging of an adult mouse liver after optical clearing.** **a** The 3D volume of virtual H&E generated from phase images obtained with 1300 nm S-qOBM after 10 hours of optical clearing was reconstructed using ImageJ. **b** A 100 $\mu$m × 100 $\mu$m square tile was selected from a 532 $\mu$m × 532 $\mu$m FOV at each depth.

#### S13. Nucleus segmentation-based on virtual fluorescence (vDAPI) images generated from qOBM images.

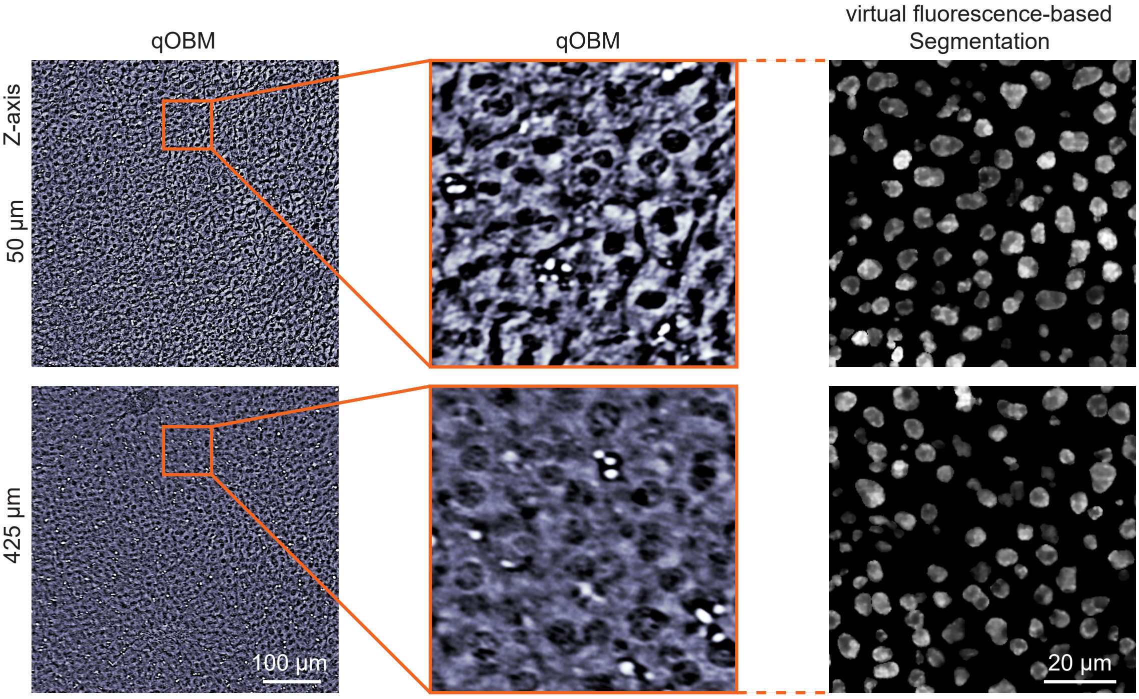


**Fig. S15 | Nucleus segmentation-based on virtual fluorescence images generated from qOBM images.** Representative qOBM images acquired at imaging depths of 50 $\mu$m and 425 $\mu$m are shown together with enlarged views of selected regions. Nuclei were segmented from virtual fluorescence images generated directly from qOBM phase images using a supervised neural network recently developed by our group [22]. This deep learning approach provides more accurate and consistent delineation of nuclear morphology, particularly in regions with reduced image contrast and increased imaging depth.

### S14. vDAPI segmentation validation for optically cleared mouse liver tissue

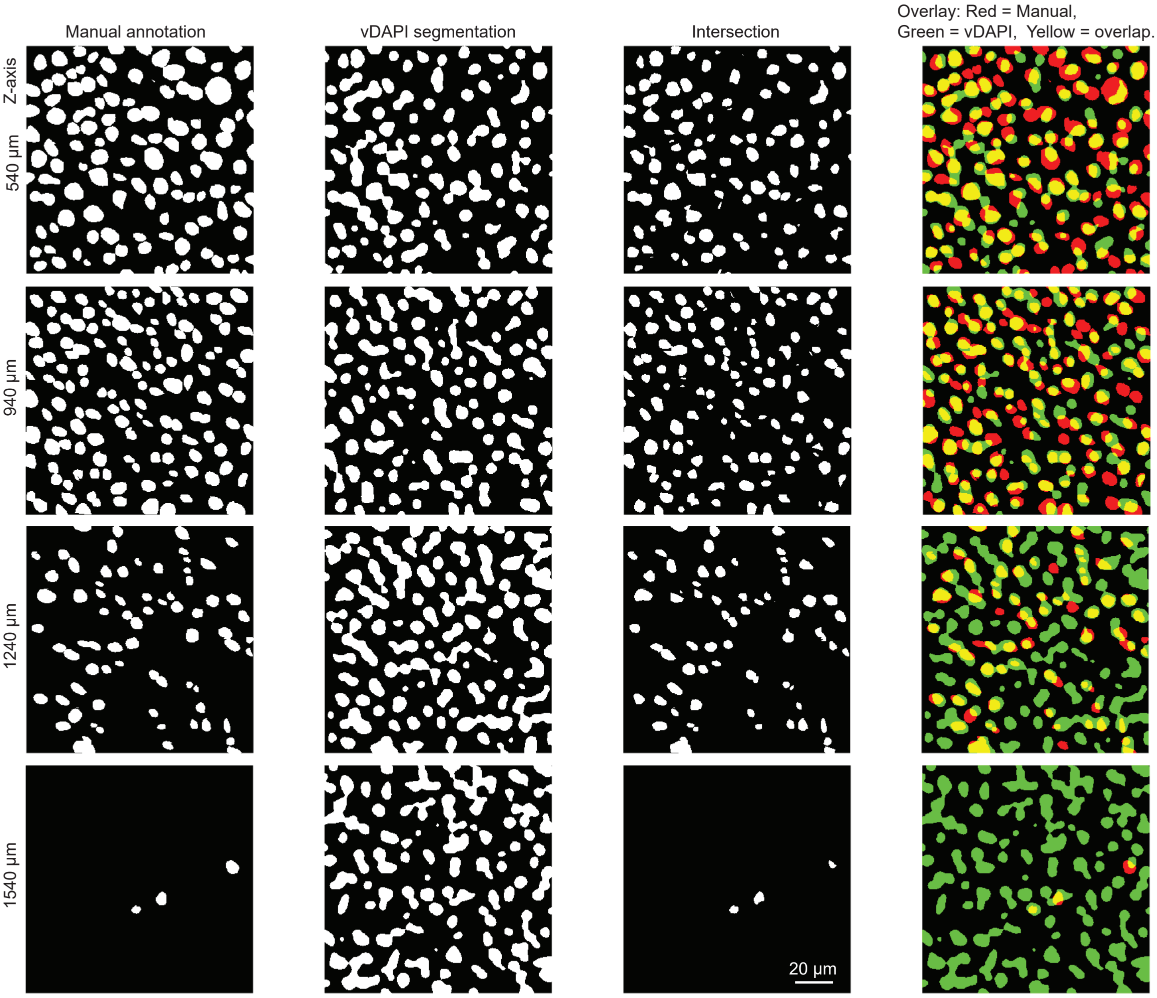


**Fig. S16 | Validation of vDAPI segmentation at different imaging depths in optically cleared mouse liver tissue.** Representative 120 $\mu$m × 120 $\mu$m regions at depths of 540, 940, 1240, and 1540 $\mu$m. Columns from left to right show manual nuclei annotations, vDAPI segmentation results, overlap between the two methods, and overlay images, respectively. In the overlay images, manually annotated nuclei are shown in red, vDAPI-segmented nuclei are shown in green, and overlapping regions are shown in yellow. Good agreement is observed at shallow imaging depths up to approximately 1000 $\mu$m. At larger depths, the number of manually identifiable nuclei decreases substantially, resulting in reduced overlap between manual annotation and vDAPI segmentation.

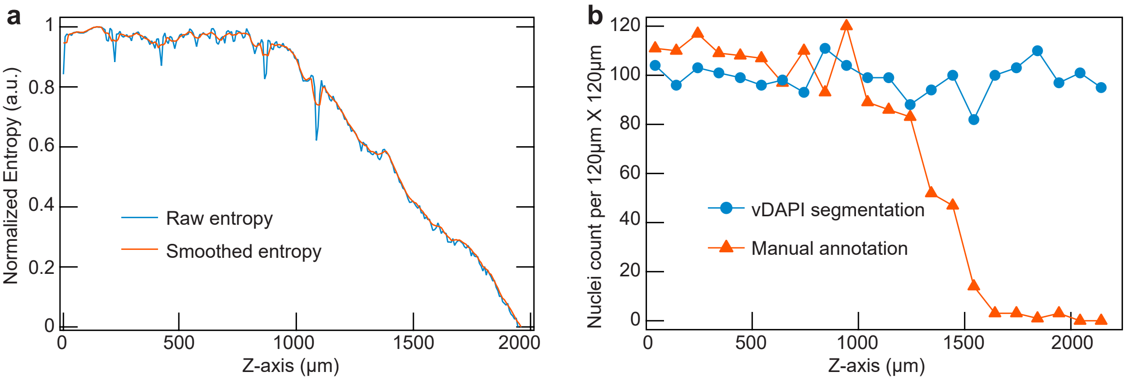


**Fig. S17 | Entropy-based imaging-depth analysis and validation of vDAPI segmentation following optical clearing in mouse liver tissue using a 20× objective.** **a**, Raw (blue curve) and smoothed (orange curve) entropy profiles as functions of imaging depth. The plotted data were smoothed using a 5-point box moving-average filter for visualization purposes. The entropy remains relatively stable up to approximately 1000 $\mu$m before decreasing with increasing depth. **b**, Comparison of nuclei counts obtained from manual annotation (orange triangles) and vDAPI-based segmentation (blue circles) as functions of imaging depth. Manually annotated nuclei were used as the ground truth for evaluating vDAPI segmentation performance. The decline in manually identifiable nuclei beyond approximately 1000 $\mu$m coincides with the entropy decrease observed in **a**.

#### S15. Ratio of maximum imaging depth to EAL in mouse liver

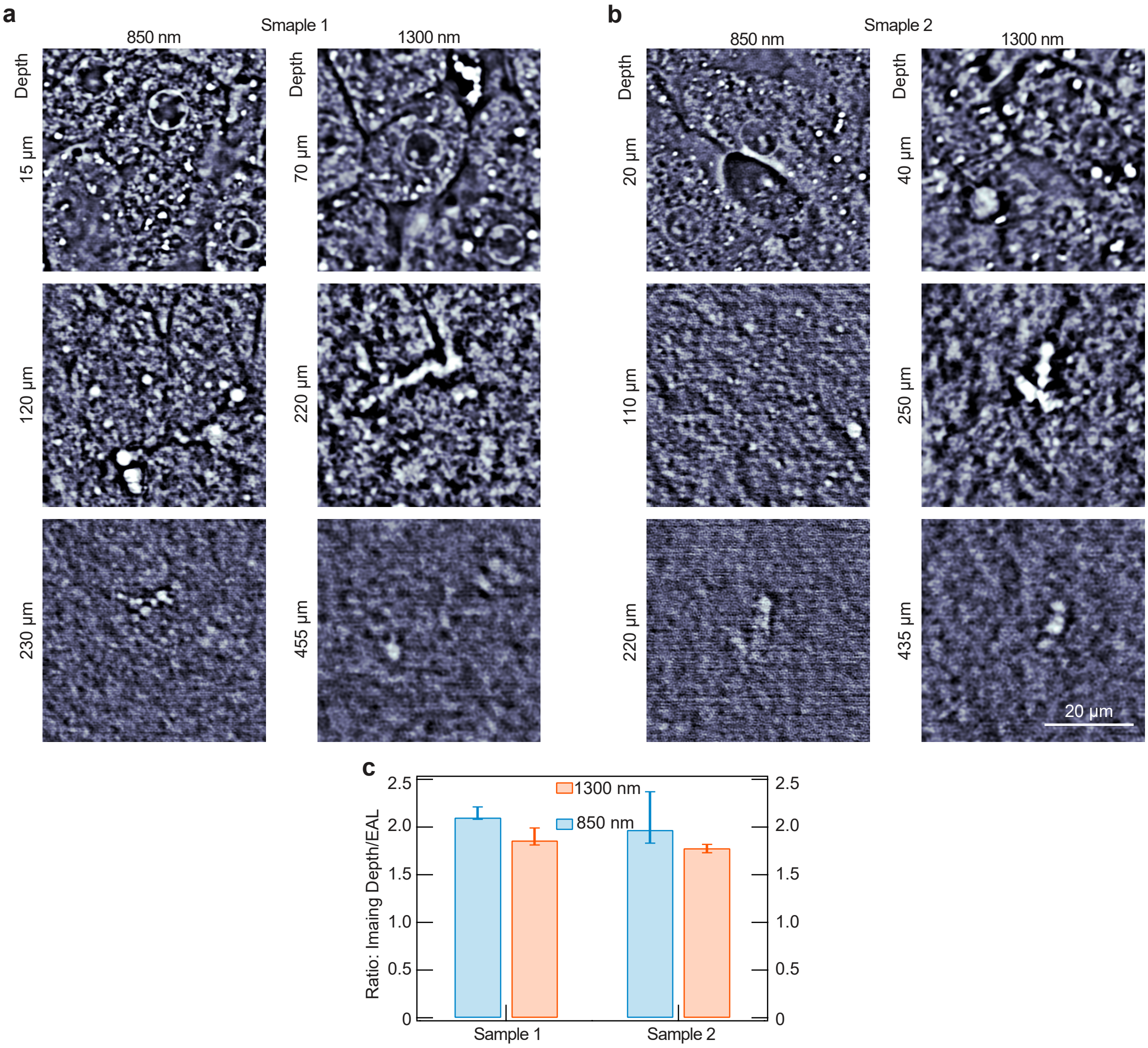


**Fig. S18 | Maximum imaging-depth-to-EAL ratio in native mouse liver (without optical clearing).** **a,b**, Representative ex vivo mouse liver images acquired at different depths from two independent mouse liver samples using 850 nm and 1300 nm illumination. A 50 $\mu$m × 50 $\mu$m tile was extracted from a 532 $\mu$m × 532 $\mu$m field of view. **c**, Ratio of maximum imaging depth to effective attenuation length (EAL) for each sample and wavelength. Error bars were derived from the imaging-depth uncertainties determined from the $1/e^2$ threshold crossings of the entropy standard-deviation bounds. Similar imaging-depth-to-EAL ratios (approximately 1.8–2.1) were observed in both samples, supporting the consistency of the relationship between imaging depth and EAL.

#### S16. Optical cleared mouse liver data

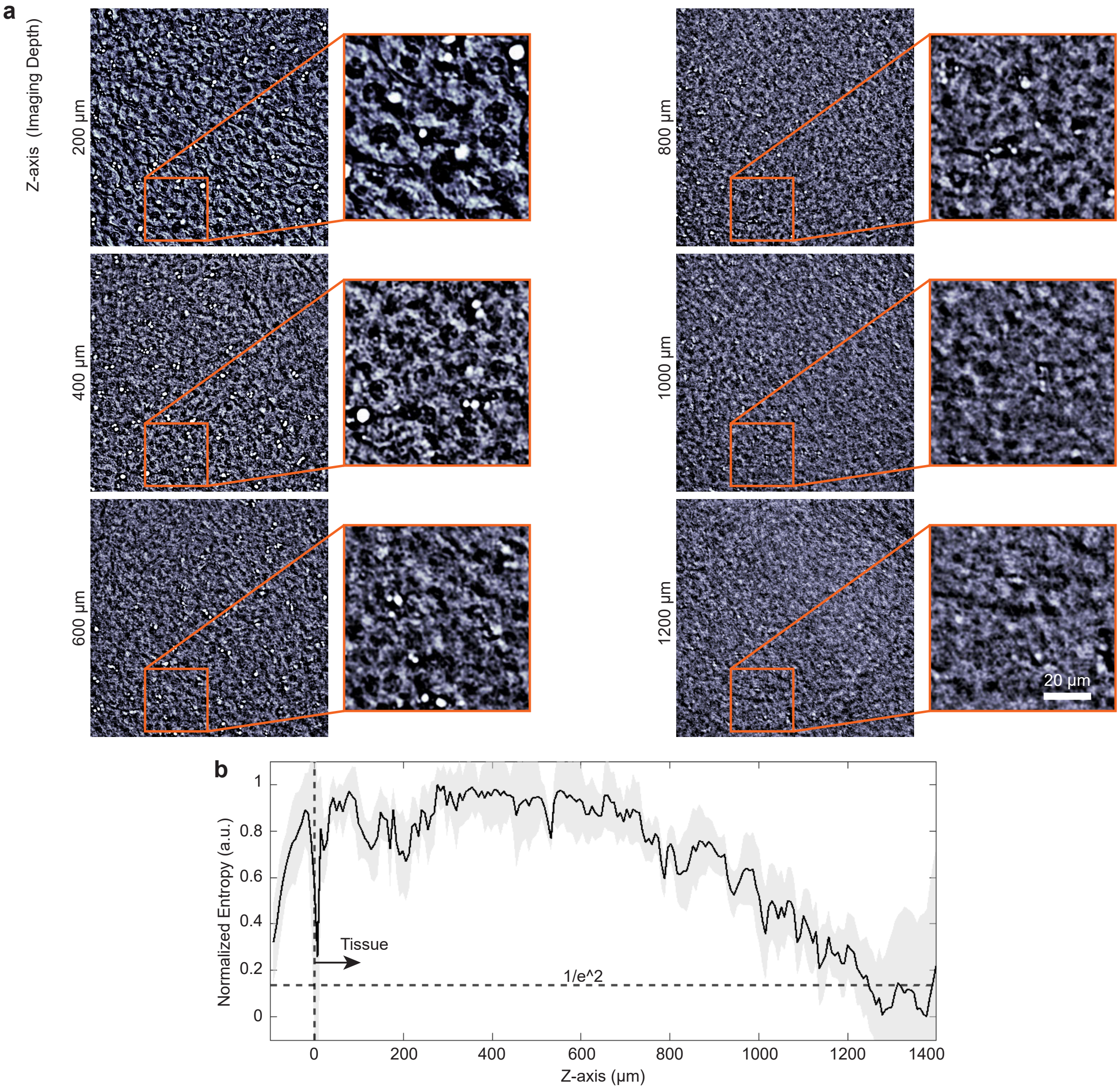


**Fig. S19 | 10 hour Optical cleared mouse liver Sample One using 20× objective.** **a**, Representative 266 $\mu$m × 266 $\mu$m image regions extracted at depths of 200, 400, 600, 800, 1000, and 1200 $\mu$m in optically cleared mouse liver tissue. Enlarged views highlight the gradual degradation of cellular and subcellular contrast with increasing imaging depth while preserving identifiable tissue morphology to depths exceeding 1 mm. A maximum imaging depth of approximately 1.25 mm was achieved in this sample, corresponding to an imaging-depth-to-EAL ratio of approximately 2.3. **b**, Mean normalized entropy as a function of imaging depth. The shaded region represents one standard deviation calculated from nine equally sized subregions distributed across the field of view. The vertical dashed line denotes the tissue surface, and the horizontal dashed line indicates the $1/e^2$ threshold used for imaging-depth determination.

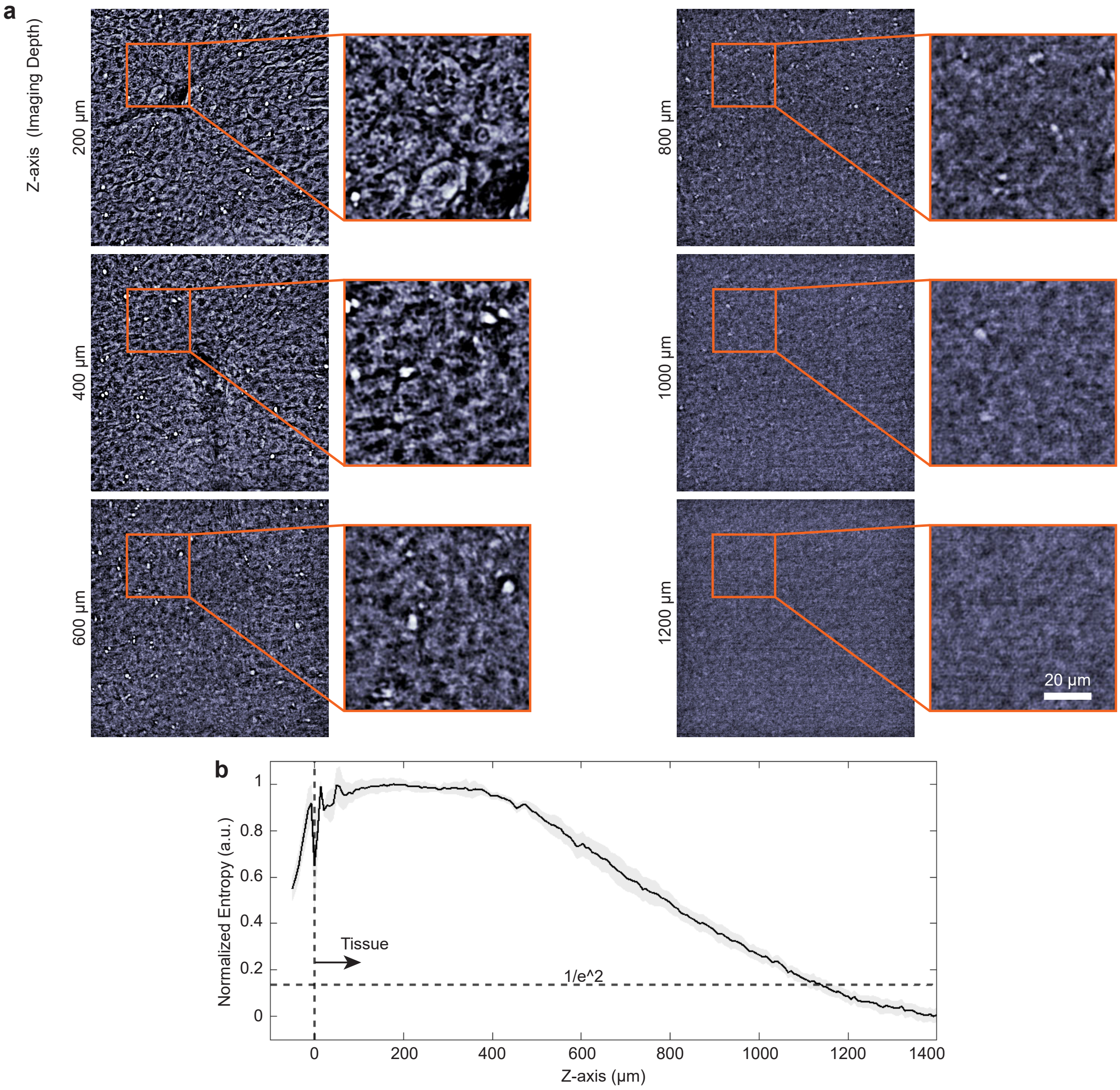


**Fig. S20 | 10 hour Optical cleared mouse liver Sample Two using 20× objective.** **a**, Representative 266 $\mu$m × 266 $\mu$m image regions extracted at depths of 200, 400, 600, 800, 1000, and 1200 $\mu$m in optically cleared mouse liver tissue. Enlarged views highlight the gradual degradation of cellular and subcellular contrast with increasing imaging depth while preserving identifiable tissue morphology to depths exceeding 0.8 mm. A maximum imaging depth of approximately 1.05 mm was achieved in this sample, corresponding to an imaging-depth-to-EAL ratio of approximately 1.9. **b**, Mean normalized entropy as a function of imaging depth. The shaded region represents one standard deviation calculated from nine equally sized subregions distributed across the field of view. The vertical dashed line denotes the tissue surface, and the horizontal dashed line indicates the $1/e^2$ threshold used for imaging-depth determination.

### References


[1] Thorlabs. *PDA20CS2 InGaAs Switchable Gain Detector User Guide.* Thorlabs (2020). URL https://www.thorlabs.com/thorproduct.cfm?partnumber=PDA20CS2. Rev. D.

[2] Prahl, S. miepython: A python library for mie scattering calculations (2026). URL https://github.com/scottprahl/miepython.

[3] Wilson, R. H., Flanagan, C. L. & Mycek, M.-A. How sensitive is the reduced scattering coefficient to changes in specific micro-scale biophysical properties of tissue scatterers? *Opt. Lett.* **51**, 865–868 (2026). URL https://opg.optica.org/ol/abstract.cfm?URI=ol-51-4-865.

[4] Mourant, J. R., Fuselier, T., Boyer, J., Johnson, T. M. & Bigio, I. J. Predictions and measurements of scattering and absorption over broadwavelength ranges in tissue phantoms. *Appl. Opt.* **36**, 949–957 (1997). URL https://opg.optica.org/ao/abstract.cfm?URI=ao-36-4-949.

[5] Hale, G. M. & Querry, M. R. Optical constants of water in the 200-nm to 200-$\mu$m wavelength region. *Appl. Opt.* **12**, 555–563 (1973). URL https://opg.optica.org/ao/abstract.cfm?URI=ao-12-3-555.

[6] Nikolov, I. D. & Ivanov, C. D. Optical plastic refractive measurements in the visible and the near-infrared regions. *Appl. Opt.* **39**, 2067–2070 (2000). URL https://opg.optica.org/ao/abstract.cfm?URI=ao-39-13-2067.

[7] Horton, N. G. *et al.* In vivo three-photon microscopy of subcortical structures within an intact mouse brain. *Nature Photonics* **7**, 205–209 (2013). URL https://doi.org/10.1038/nphoton.2012.336.

[8] Parsa, P., Jacques, S. L. & Nishioka, N. S. Optical properties of rat liver between 350 and 2200 nm. *Appl. Opt.* **28**, 2325–2330 (1989). URL https://opg.optica.org/ao/abstract.cfm?URI=ao-28-12-2325.

[9] Mitchell, H., Hamilton, T., Steggerda, F. & Bean, H. The chemical composition of the adult human body and its bearing on the biochemistry of growth. *Journal of Biological Chemistry* **158**, 625–637 (1945). URL https://www.sciencedirect.com/science/article/pii/S0021925819513394.

[10] Kou, L., Labrie, D. & Chylek, P. Refractive indices of water and ice in the 0.65- to 2.5-$\mu$m spectral range. *Appl. Opt.* **32**, 3531–3540 (1993). URL https://opg.optica.org/ao/abstract.cfm?URI=ao-32-19-3531.

[11] Kleinfeld, D. & Denk, W. in *Two-photon imaging of neocortical microcirculation* (eds Yuste, R., Lanni, F. & Konnerth, A.) *Imaging Neurons: A Laboratory Manual* 23.21–23.15 (Cold Spring Harbor Laboratory Press, Cold Spring Harbor, NY, 2000).

[12] Theer, P. & Denk, W. On the fundamental imaging-depth limit in two-photon microscopy. *J. Opt. Soc. Am. A* **23**, 3139–3149 (2006). URL https://opg.optica.org/josaa/abstract.cfm?URI=josaa-23-12-3139.

[13] Wang, M. *et al.* Comparing the effective attenuation lengths for long wavelength in vivo imaging of the mouse brain. *Biomed. Opt. Express* **9**, 3534–3543 (2018). URL https://opg.optica.org/boe/abstract.cfm?URI=boe-9-8-3534.

[14] Crunkleton, V. & Hong, G. In vivo tissue clearing with tartrazine and other dye molecules. *Communications Biology* **9**, 895 (2026). URL https://doi.org/10.1038/s42003-026-10610-4.

[15] Du, H., Fuh, R.-C. A., Li, J., Corkan, L. A. & Lindsey, J. S. Photochemcad: A computer-aided design and research tool in photochemistry. *Photochemistry and Photobiology* **68**, 141–142 (1998).

[16] Dixon, J. M., Taniguchi, M. & Lindsey, J. S. Photochemcad 2. a refined program with accompanying spectral databases for photochemical calculations. *Photochemistry and Photobiology* **81**, 212–213 (2005).

[17] Sai, T., Saba, M., Dufresne, E. R., Steiner, U. & Wilts, B. D. Designing refractive index fluids using the kramers–kronig relations. *Faraday Discuss.* **223**, 136–144 (2020). URL http://dx.doi.org/10.1039/D0FD00027B.

[18] Jung, S.-M. *Additive Cauchy Equation*, 19–86 (Springer New York, New York, NY, 2011). URL https://doi.org/10.1007/978-1-4419-9637-4_2.

[19] Shabbir, M. W., Biswas, S., Kajla, R., Nadella, S. & Ou, Z. Designing refractive index fluids of food dye for light propagation through scattering media. *MRS Communications* **15**, 432–440 (2025). URL https://doi.org/10.1557/s43579-025-00729-6.

[20] Mota, M. C., Carvalho, P., Ramalho, J. & Leite, E. Spectrophotometric analysis of sodium fluorescein aqueous solutions: Determination of molar absorption coefficient. *International Ophthalmology* **15**, 321–326 (1991).

[21] Minó, A., Zeppa, L. & Ambrosone, L. Excess absorbance as a novel approach for studying the self-aggregation of vital dyes in liquid solution. *International Journal of Molecular Sciences* **24**, 1645 (2023). URL https://www.mdpi.com/1422-0067/24/2/1645.

[22] Li, Z. *et al.* Supervised 3d virtual fluorescence and pseudo-h&e staining of fresh bulk tissues via multimodal qobm and fluorescence microscopy (2026). URL https://doi.org/10.64898/2026.10.21.760751.
